# Cooperation in nonlinear public goods games: exact results from Bernstein polynomials

**DOI:** 10.64898/2026.11.30.770347

**Authors:** Marco Archetti

**Affiliations:** Department of Biology, Pennsylvania State University, University Park, PA, USA; Huck Institutes of the Life Sciences, Pennsylvania State University, University Park, PA, USA

**Keywords:** Public goods games, Evolutionary game theory, Cooperation, Replicator dynamics, Bernstein polynomials, Formal verification

## Abstract

Many organisms and cells produce public goods whose benefit rises along an S-shaped curve with the number of producers. Such nonlinear public goods games predict that producers and non-producers can coexist without assortment, but because their equilibria are roots of a polynomial of high degree, earlier work classified the possible dynamics and approximated the equilibria for large groups, without proofs of accuracy. Here I use the properties of Bernstein polynomials to answer three biological questions exactly: when producers persist, where the population settles, and how much fitness selection forfeits. New results are: (i) with a constant cost, the gradient is, up to constants, the derivative of mean fitness, so, when the benefit never decreases, every stable mixture lies below the frequency of producers that maximises mean fitness; (ii) for every S-shaped benefit, outcomes change only through one fold and two transcritical bifurcations; (iii) the classical closed-form equilibria are correct to first order in the inverse group size, with the next term and an explicit error bound for every group size; (iv) producers persist only below a critical group size, which grows as the inverse of the cost for a smooth benefit and as its inverse square for a step-like one, because the largest cost at which producers persist is then the envelope of the Bernstein basis, which falls as the inverse square root of group size; (v) the fitness lost at the stable mixture has a closed form and, for a steep benefit, reaches about half of the attainable benefit before producers collapse; (vi) raising the threshold raises the frequency of producers except near collapse, correcting an earlier claim. All results are checked numerically, and the error bound is verified formally in Lean.

## 1 Introduction

Individuals in many species often contribute to the provision of collective benefits for their group, and many types of cells in multicellular organisms secrete molecules that benefit their neighbours too: collective hunting in carnivores (Creel 1992; MacNulty et al. 2012), siderophore production in bacteria (Griffin et al. 2004) and growth factor release in cancer cells (Archetti et al. 2015) are known examples. Production is costly to the producer, the benefit is shared within the group, it usually rises with the number of producers, and generally rises along versions of an S-shaped curve: slowly at first, then steeply, then saturating. Evolutionary game theory then predicts that producers and non-producers can coexist at a stable mixture, alongside outcomes in which one type is lost (Motro 1991; Hauert et al. 2006; Archetti & Scheuring 2011, 2012).

This is what sets nonlinear public goods apart from the N-person Prisoner’s Dilemma, the default model of cooperation, in which the benefit is linear. There every additional producer adds the same benefit, the gradient of selection does not depend on the frequency of producers, and non-producers win unless the share of its own contribution that returns to a producer exceeds its cost, which requires unrealistically small groups. With a nonlinear benefit, producing pays most where one more producer changes the outcome for the group, and producers and non-producers can coexist without relatedness, assortment or enforcement (Archetti & Scheuring 2012). Coexistence of producers and non-producers is common in microbes and cancer cells, and the maximal growth of mixed groups at intermediate frequencies of producers, observed in bacteria, yeast and cancer cells, is a signature of a nonlinear benefit (Archetti, Scheuring & Yu, in preparation).

Three questions about such populations matter biologically. When can producers persist, and how large can groups be before production collapses? Where does the population settle, and how does that position respond to the cost of production, the size of the group and the threshold of the benefit? And how much fitness does the population forfeit because selection acts on individuals rather than on the group? This paper answers all three exactly for the standard model: an infinite, well-mixed population, random groups of fixed size and the replicator dynamics. Other questions raised by nonlinear public goods are either parts of these three, or need a different model (Section 13).

These problems can be analysed using public goods games. With a linear benefit the outcome follows at once, because the gradient of selection is constant. With a nonlinear benefit, instead, it is a polynomial of degree n − 1 in the frequency of producers, and its roots, the equilibria, cannot in general be found in closed form. The analysis therefore used to require case-by-case work: Motro (1991) showed how concave and convex benefits change the outcome, Hauert et al. (2006) analysed geometric benefits (synergy and discounting), for which the gradient has a closed form, and Bach et al. (2006) and Souza et al. (2009) and Archetti (2009a) analysed threshold benefits. Analytical results were therefore limited to particular benefits. In economics the same games are participation games, in which contributing pays only when one is pivotal (Palfrey & Rosenthal 1984).

An observation first made by Cuesta et al. (2007) enabled Archetti (2013) to find a solution to characterize the dynamics exactly: the gradient of selection of the replicator dynamics is a polynomial in Bernstein form (Bernstein 1912; Lorentz 1953) whose coefficients are the gains from producing in groups of each composition. The properties of such polynomials then turn questions about the dynamics into questions about a finite sequence of numbers, which makes nonlinear public goods games analytically tractable.

Archetti’s analysis (2013, 2018) presented this method for non-theoreticians, with examples from the game theory of cancer. Several of its statements were informal: that the gains of a sigmoid benefit increase for i < h and decrease afterwards; that some outcomes occur only if h > ½ or h < ½; and that the equilibria are approximated by closed forms (its Eqs. 21–24 and 25–27) whose accuracy was shown only in figures. Peña et al. (2014) then proved general results: the stability of the pure populations follows from the signs of the first and last gains, the number of interior equilibria is bounded by the number of sign changes of the gains, and when the gains rise and then fall the dynamics fall into a short list of cases determined by the maximum of the gradient and the first and last gains. These existing results follow from known properties of Bernstein polynomials, established for every two-strategy multiplayer game, with exact conditions that include the boundary cases.

Neither Archetti (2013, 2018) nor Peña et al. (2014) consider the mean fitness of the population, the link between the shape of a continuous benefit function and the shape of the gains, or large groups. These omissions matter biologically. Mean fitness measures how well the population does, and is what experiments comparing the growth of mixed cultures measure. The link between the benefit and the gains is what allows conclusions for every S-shaped benefit, not only for the examples computed. And large groups are where approximations are needed, because the gradient is then a polynomial of high degree. Archetti (2018) added the Voronovskaya approximation of the gradient for large groups, a step-function approximation for steep benefits and an example with three strategies, but its classification remained informal and its approximations were tested only in figures.

### Bernstein polynomials

Bernstein (1912) introduced the polynomials B_n_f(x) = ∑_i_ f(i/n) p_i_,_n_(x), where p_i_,_n_(x) is the binomial probability of i successes in n trials with success probability x, to give a probabilistic proof of Weierstrass’s theorem that every continuous function on [0, 1] can be approximated uniformly by polynomials. Voronovskaya (1932) showed that the error falls as 1/n, and Lorentz (1953) collected the classical theory. Any polynomial can be written in this basis, as a weighted sum of binomial probabilities; the weights are its Bernstein coefficients. The basis became central to computer-aided design, where curves are drawn and controlled through their coefficients, and to the certified computation of the roots of polynomials (Lane & Riesenfeld 1981; Farouki 2012). Three of its properties matter here. The end-point values: the polynomial equals its first coefficient at x = 0 and its last at x = 1. The variation-diminishing property: the polynomial changes sign in (0, 1) no more often than its sequence of coefficients does. It follows from the total positivity of the Bernstein basis (Schoenberg 1930; Karlin 1968). And shape preservation: if the coefficients rise and then fall, the polynomial has at most one maximum. In a public goods game the coefficients of the gradient of selection are the gains from producing in groups of each composition, which Bach et al. (2006) called the *gain function*; these properties therefore turn questions about the dynamics into questions about a finite sequence of numbers.

### Earlier work in population genetics

The Bernstein form of the gradient of selection appeared, without the name, long before it was used in game theory. Matessi & Jayakar (1976) studied altruists and non-altruists interacting in groups of size N formed at random, with fitness depending on the number of altruists in the group. They showed that the population-level fitness of an altruist is the binomial average, over the number i of altruists among its N − 1 group-mates, of the fitness of an altruist in a group with i + 1 altruists, and that the fitness of a non-altruist is the binomial average of its fitness in a group with i altruists (their Eq. 2.1). What matters for selection, they noted, is therefore the comparison between an altruist in a group with i + 1 altruists and a non-altruist in a group with i: the *gain function* of Bach et al. (2006). From the first and last values of this sequence they derived when altruism is favoured when rare and when common; for fitness linear in the number of altruists they obtained four regimes (dominance of either type, stable coexistence and bistability); and they showed that when fitness depends on the proportion rather than the number of altruists, altruism cannot be favoured at all frequencies in large enough groups. Cohen & Eshel (1976), independently and at the same time, wrote the change in frequency of altruists in colonies founded by N randomly sampled individuals as binomial sums in the same way, derived the same end-point conditions, and analysed a threshold good (fig wasp males that tunnel out of the fig when at least K of them work): selection acts against workers at both ends, but for a small cost there is an unstable and a stable interior equilibrium, the bistable case of Section 7. Karlin & Matessi (1983) and Matessi & Karlin (1984, 1986) defined, for a group with i altruists, the cost of altruism (the fitness an altruist loses relative to switching) and its benefit (the total fitness its group-mates gain), and averaged both with binomial weights, that is, as Bernstein polynomials. For a public goods game their average cost is −β(x), minus the gradient of selection of Section 2, their average benefit is (n − 1)B(x), and their identities imply 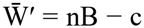, the identity of Theorem 1 (Section 4). None of these papers used the variation-diminishing or shape-preserving properties of Bernstein polynomials, or classified the dynamics for nonlinear benefits: their question was when altruism can invade and go to fixation. This is notable because Karlin had written the standard account of total positivity (Karlin 1968), the theory from which the variation-diminishing property follows.

### Bernstein polynomials in public goods games

Bach, Helvik & Christiansen (2006) introduced the gain function of two-strategy multiplayer games. The same comparison had been identified, without a name, by Matessi & Jayakar (1976), as described above. They used it to find the evolutionarily stable strategies of threshold games and how they change with the cost (ESS bifurcations), but their analysis was specific to threshold benefits and did not use Bernstein polynomials. Cuesta et al. (2007) noted that it is a polynomial in Bernstein form and suggested that the variation-diminishing property could simplify the analysis of such games. The remark was made in a working paper on rewarding cooperation, and they did not use it to analyse nonlinear benefits. Archetti (2013) was the first to use the properties of Bernstein polynomials to analyse a public goods game with a nonlinear benefit: with the end-point values, the variation-diminishing property and Bernstein’s theorem it obtained the five possible types of dynamics for a sigmoid benefit and an approximate closed form for the equilibria, applied to the production of growth factors by cancer cells. His analysis was incomplete: his classification used strict inequalities only, assumed without proof that the gains of a sigmoid benefit rise and then fall, and tested the closed form only numerically. Peña et al. (2014) then extended Archetti (2013) beyond strict inequalities and proved that gains that rise and then fall give a gradient of selection with a single maximum. Archetti (2018) presented the method as a tutorial and used it to approximate the equilibria. In passing, it also noted that for a threshold benefit the peak of the gradient of selection coincides with the envelope of the Bernstein basis (Mabry 2003; Mabry & Ábrego 2004), a link that Section 7 makes precise. Table 1 lists each original result, what later work added, what was still missing and what the present paper adds.

**Table 1.** What was known before this paper and what this paper adds. The first four rows are known results that the paper uses, to which it adds nothing; the other rows are its results. For each result: where it was first stated, what later work added, what was still missing before this paper, and what this paper adds (new: stated or proved here for the first time; exact: stated before, made exact or general here; restated: complete before this paper, repeated here because later results rest on it).

| **Result** | **First stated** | **What later work added** | **Still missing before this paper** | **In this paper** |
|---|---|---|---|---|
| Gain function: the gain from producing in a group with i other producers | Matessi & Jayakar (1976) used it without naming it | Eq. 2.1. Bach et al. (2006) named it gain function | Nothing | Restated: Section 2 (used throughout) |
| The gradient of selection is a polynomial in Bernstein form; the variation-diminishing property could simplify the analysis | Matessi & Jayakar (1976), Matessi & Karlin (1984): As a binomial average, unnamed: Cuesta et al. (2007) | Archetti (2013): first used to analyse a nonlinear public good; Peña et al. (2014), Eq. 2: a general theory of rest points; Archetti (2018), Section 2.4: tutorial | Nothing | Restated: Section 2 |
| x = 0 is stable if Δb<sub>0</sub> < c; x = 1 is stable if Δb<sub>n−1</sub> > c | Archetti (2013); as conditions for invasion when rare and when common: Matessi & Jayakar (1976) ); Cohen & Eshel (1976), Corollaries 3.1–3.2 | Peña et al. (2014), Result 1: the boundary cases | Nothing | Restated: P1, Proposition 1 |
| The number of interior rest points is at most the number of sign changes of the gains | Archetti (2013) | Peña et al. (2014), Property 2: every two-strategy multiplayer game | Nothing | Restated: P2 |
| A sigmoid benefit gives at most one interior stable rest point | Archetti (2013) | Peña et al. (2014), Remark 3 and Result 5: gains that rise and then fall give a gradient with a single maximum | A proof that a continuous S-shaped benefit, such as the logistic, gives gains that rise and then fall | Exact: Lemma 2 and Proposition 3 prove it for every S-shaped benefit |
| Five types of dynamics | Archetti (2013); for a threshold good, the bistable case with a stable mixture: Cohen & Eshel (1976) | Peña et al. (2014), Result 5: exact conditions, with the boundary cases, for any gains that rise and then fall; Archetti (2018), Fig. 3: illustration | Which cases a given benefit shape allows (the role of h = ½); the exact condition for bistability | Exact: Theorem 2 (role of h = ½; bistable iff 1 < nh < n − 1) |
| Closed-form equilibria for large n | Archetti (2013), Eq. 5 | Archetti (2018), Eqs. 20–24: the Voronovskaya approximation and a step-function approximation, compared with exact values in figures | A proof, the order of the error, and an error bound | New: Theorem 3 and Corollary 4 (first proof, error of order 1/n, next term); Theorem 7 (explicit bound, verified in Lean) |
| Largest group with producers | Qualitative: Matessi & Jayakar (1976), altruism cannot be favoured at all frequencies in large enough groups when fitness depends on the proportion of altruists | — | How the largest group depends on the cost, for a smooth benefit and for a threshold that is a fixed fraction of the group | New: Corollaries 5 and 6 (grows as 1/c and as 1/c<sup>2</sup>) |
| Largest cost with producers for a threshold benefit: the peak of the pivot probability, which is the envelope of the Bernstein basis and falls as 1/√n | Peak as pivot probability: Palfrey & Rosenthal (1984); link to the envelope of the Bernstein basis (Mabry 2003; Mabry & Ábrego 2004): Archetti (2018), p. 10, as a remark | De Jaegher (2020): closed form of the peak | Bounds valid in every group; monotonicity when the threshold grows with n; a link between the smooth and threshold limits | New: Lemmas 4–6 (identity, bounds in every group, monotonicity); Approximation 1 (one formula from smooth to threshold) |
| Effect of c, n and h on the stable mixture | Archetti (2013), numerically | Peña et al. (2014): monotonicity in the cost | Proofs for n and h; the claim that raising h always raises the frequency of producers fails near the fold | New: Propositions 5–7 (correction for h) |
| Bifurcations between the five cases | For threshold games: Bach et al. (2006), how the stable strategies change with the cost | None | The bifurcations for every S-shaped benefit: which separate the five cases, and how many | New: Theorem 5 (one fold, two transcritical) |
| Mean fitness and the cost of selection | Matessi & Karlin (1984, 1986): average cost and benefit functions whose identities imply W̄′ = nB − c (not used to locate the equilibria); the identities first appear in Karlin & Matessi (1983) to locate the equilibria | Sandholm (2001): every two-strategy population game has a potential | The explicit potential and its link to mean fitness | New: Theorem 1, Corollaries 1–3, Theorem 6. (Theorem 1 is the public goods case of the Matessi–Karlin identity; its consequences are new) |

The results are organised around the three questions (whether producers persist, where they settle and what selection costs the population). On persistence, Section 5 derives the shape of the gains from the shape of the benefit and classifies the dynamics for every S-shaped benefit, with explicit conditions for symmetric benefits such as the logistic (exact here; stated informally before); Section 8 shows that outcomes change only through one fold and two transcritical bifurcations (new); and Sections 6 and 7 give the largest group in which producers persist, which grows as 1/c for a smooth benefit and as 1/c^2^ for a step-like one (new); for a step-like benefit, Section 7 identifies the largest cost at which producers persist with the envelope of the Bernstein basis, which gives bounds valid in every group, proves that it falls with group size, and leads to one formula joining the smooth and step-like limits (new; the link was noted by Archetti 2018). On position, Section 6 proves that the classical closed-form equilibria for large groups are correct to order 1/n and gives the next term (first proof; the next term is new), Section 11 gives an explicit error bound valid for every group size, verified formally (new), and Section 9 shows how the equilibria move with the cost, the group size and the threshold, correcting an earlier claim about the threshold (new). On cost, Section 4 shows that with a constant cost the gradient of selection is, up to constants, the derivative of the population’s mean fitness, so that, when the benefit never decreases, a stable mixture always lies below the frequency of producers that maximises mean fitness (new; that a potential exists was known, Sandholm 2001), the identity behind it follows from Matessi & Karlin 1984), and Section 10 gives the fitness lost at the stable mixture in closed form (new). Sections 2 and 3 set out the model and the known results on which these build, and Section 12 reports numerical checks of every result. In short, the Bernstein form of the gradient of selection turns the three biological questions into statements about a finite sequence of gains that can be proved exactly; this paper proves them, as described in Table 1.

## 2 Model and notation

The model is the standard public goods game described in Archetti (2018): a large, well-mixed population in which groups of n ≥ 2 individuals form at random, producers pay a cost c and every member of a group with j producers receives a benefit b(j). Throughout, x ∈ [0, 1] is the frequency of producers and

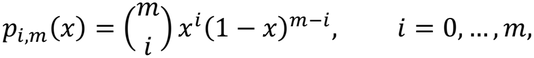

is the probability that i of m randomly drawn individuals are producers (the Bernstein basis of degree m). The fitness of producers and non-producers and the mean fitness of the population are

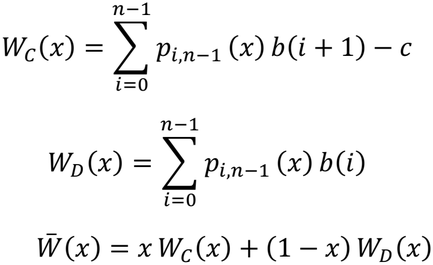

The replicator dynamics are 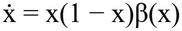, with gradient of selection β = W_C_ − W_D_. Writing Δb_i_ = b(i + 1) − b(i) for the increments of the benefit and d_i_ = Δb_i_ − c for the gains from producing when i of the other n − 1 group members produce,

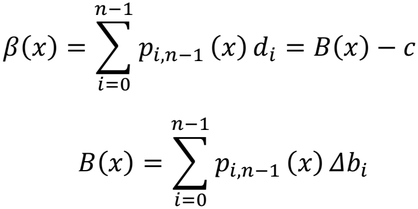

where the second form uses ∑_i_ p_i,n−1_(x) = 1. Archetti’s notation folds the cost into the increments; here Δb_i_ is cost-free and the gains d_i_ carry the cost, so that the comparisons “c against Δb_0_” in Archetti’s classification read the same.

A rest point is an x with 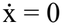; the pure populations x = 0 and x = 1 are always rest points, and an interior rest point is a root of β in (0, 1). Stable means asymptotically stable. For the logistic benefit of Archetti (2018),

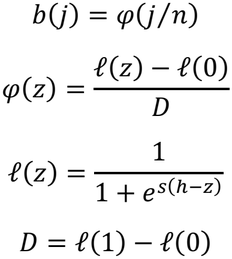

with threshold h and steepness s > 0; b(0) = 0 and b(n) = 1. The profile φ does not depend on n, which matters in Section 6. The examples use n = 20, h = 0.4, s = 10 and c = 0.03 unless stated.

In short, everything is determined by the n numbers d_0_, …, d_n−1_: they are the coefficients of the gradient of selection in Bernstein form.

## 3 Bernstein toolkit and known results

Five properties of polynomials in Bernstein form (Lorentz 1953; Farouki 2012) do all the work in public goods games (Archetti 2018). For a polynomial g(x) = ∑_i=0_^m^ p_i,m_(x) a_i_ with coefficients a_0_, …, a_m_, write S(a) for the number of sign changes in the sequence a after deleting zeros.

### P1 (end points)

g(0) = a_0_ and g(1) = a_m_, because p_i,m_(0) = 1 only for i = 0 and p_i,m_(1) = 1 only for i = m.

### P2 (variation diminishing)

The number of roots of g in (0, 1), counted with multiplicity, equals S(a) − 2j for some integer j ≥ 0. *Proof*. For x ∈ (0, 1) put t = x/(1 − x) ∈ (0, ∞); then g(x) = (1 − x)^m^ Q(t) with Q(t) = ∑_i_ C(m, i) a_i_ t^i^. The map x ↦ t is a bijection of (0, 1) onto (0, ∞) that preserves multiplicities, and the coefficients C(m, i)a_i_ have the signs of a_i_, so the statement is Descartes’ rule of signs for Q, including its parity clause. ∎

#### P3 = Lemma 1

**(derivative)**. g′(x) = m ∑_i=0_^m−1^ p_i,m−1_(x)(a_i+1_ − a_i_). *Proof*. Differentiating the basis gives p′_i,m_ = m(p_i−1,m−1_ − p_i,m−1_), with p_−1,m−1_ = p_m,m−1_ = 0; summing against a_i_ and collecting the coefficient of each p_i,m−1_ gives the result. ∎

### P4 (shape)

By Lemma 1, if the coefficients do not decrease then g does not decrease; if they rise to a peak and then fall, the coefficients of g′ change sign at most once, from + to −, so by P2 g′ has at most one root in (0, 1) and g rises and then falls, or is monotone (Peña et al. 2014, Remark 3).

### P5 (approximation)

For f continuous on [0, 1], the Bernstein polynomial B_m_ f(x) = ∑_i_ p_i,m_(x) f(i/m) converges uniformly to f (Bernstein 1912). If f has two continuous derivatives, m[B_m_ f(x) − f(x)] → x(1 − x)f″(x)/2 (Voronovskaya 1932), and (B_m_ f)′ → f′ and (B_m_ f)″ → f″ uniformly (Lorentz 1953). If f has three continuous derivatives, m[(B_m_ f)′ − f′] → [x(1 − x)f″/2]′ uniformly on [0, 1] (Floater 2005; López-Moreno et al. 2002).

Applied to the gradient of selection (m = n − 1, a_i_ = d_i_), P1 and P2 give the two results of Peña et al. (2014) that the rest of the paper builds on. We restate them in our notation, assuming the gains are not all zero.

#### Proposition 1

**(pure populations; Peña et al. 2014, Result 1)**. x = 0 is stable if and only if the first non-zero gain is negative, and x = 1 is stable if and only if the last non-zero gain is positive.

#### Proposition 2

**(gains that rise and then fall; Peña et al. 2014, Result 5)**. Suppose the gains rise to a peak and then fall, and let 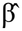 be the maximum of β on [0, 1]. If 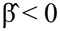 there is no interior rest point and x = 0 is the only stable rest point. If 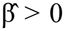, then: if d_0_ < 0 and d_n−1_ < 0 there are two interior rest points, the lower unstable and the upper stable, and x = 0 is also stable; if d_0_ < 0 < d_n−1_ there is one, unstable, and both pure populations are stable; if d_0_ > 0 > d_n−1_ there is one, stable, and both pure populations are unstable; if d_0_ > 0 and d_n−1_ > 0 there is none and x = 1 is the only stable rest point. If 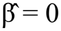 and the maximum is interior, it is a double root and is semi-stable.

In short, the first and last gains decide the fate of the pure populations, the number of sign changes bounds the number of mixed equilibria, and when the gains rise and then fall the dynamics are one of five types. What Proposition 2 leaves open, and what Sections 4–7 supply, is when a given benefit produces gains of that shape, which type occurs, where the equilibria lie, and how well the population does there.

## 4 The gradient of selection is a derivative

The gradient of selection compares producers with non-producers; the mean fitness describes how well the population as a whole does. With a constant cost the two are tied by an exact identity, and the identity settles how the population fares at its equilibria.

### Theorem 1

**(mean-fitness identity)**. For any benefit b and constant cost c,

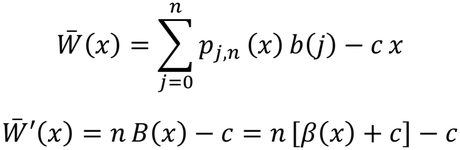

*Proof*. Since x p_i,n−1_(x) = ((i + 1)/n) p_i+1,n_(x) and (1 − x) p_i,n−1_(x) = ((n − i)/n) p_i,n_(x), the terms of x W_C_ + (1 − x) W_D_ that carry b(j) add up to p_j,n_(x) b(j)[j/n + (n − j)/n] = p_j,n_(x) b(j), and the cost terms add up to cx. This is the first identity. Lemma 1 with m = n and a_j_ = b(j) gives the derivative of the sum as n ∑_i_ p_i,n−1_(x) Δb_i_ = nB(x). ∎

### Corollary 1

**(mean fitness at the equilibria)**. At every interior rest point, stable or unstable, 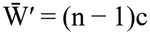. Hence, if c > 0, no interior rest point is a local maximum of the mean fitness: a population at a stable mixture would be fitter with more producers. If, in addition, the benefit never decreases, 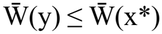 for every y below an interior rest point x*, so the mean fitness is highest at a frequency above every interior rest point. If x = 1 is stable (d_n−1_ > 0), then 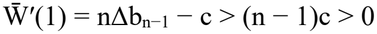, so full production is a local maximum of the mean fitness on [0, 1].

*Proof*. At an interior rest point β = 0, so Theorem 1 gives 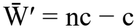. If the benefit never decreases, W_C_ and W_D_ are Bernstein polynomials with coefficients that do not decrease, so neither decreases with x (P4); 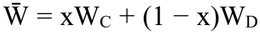 is at most the larger of the two; and at a rest point 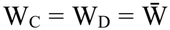. Hence 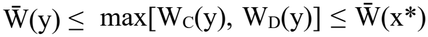 for y < x*, and since 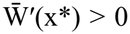 the maximum of 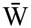 on [0, 1] is attained above x*. At x = 1, B(1) = Δb_n−1_ by P1. ∎

### Corollary 2

**(potential)**. Let 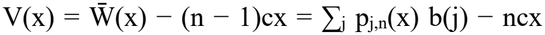. Then V′ = nβ, and along solutions of the replicator dynamics

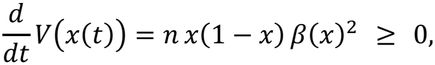

with equality only at rest points. So V is a strict Lyapunov function, every solution converges to a rest point, and the stable rest points are the strict local maxima of V on [0, 1]. *Proof*. Theorem 1 and the chain rule. ∎

Corollary 2 has a plain reading. If J is the number of producers in a random group, V = E[b(J)] − cE[J]: the benefit a member receives minus the total cost paid by the whole group. The mean fitness instead subtracts the cost per member, cE[J]/n. Selection therefore acts as if every individual bore the whole group’s cost, which is why it stops at fewer producers than would maximise mean fitness.

### Remark

**(earlier work)**. Theorem 1 is the public goods case of an identity of Matessi & Karlin (1984, 1986). The identities first appear in Karlin & Matessi (1983). For producers and non-producers with fitness φ_C_(j) and φ_D_(j) in a group with j producers, they defined the cost c_MK_(j) = φ_D_(j − 1) − φ_C_(j) and the benefit b_MK_(j) = (j − 1)[φ_C_(j) − φ_C_(j − 1)] + (n − j)[φ_D_(j) − φ_D_(j − 1)]. Their binomial averages γ_MK_(x) and β_MK_(x), with weights p_i,n−1_(x) on j = i + 1, satisfy γ_MK_ = W_D_ − W_C_ and β_MK_ = xW_C_′ + (1 − x)W_D_′, so that 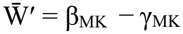. With φ_C_(j) = b(j) − c and φ_D_(j) = b(j), γ_MK_ = −β and β_MK_ = (n − 1)B, which gives 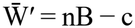. Matessi & Karlin did not use the identity to locate the equilibria relative to the maximum of mean fitness, as Corollaries 1–3 do, or to construct the potential of Corollary 2.

### Corollary 3

**(mean fitness above the stable mixture)**. Suppose the increments Δb_i_ rise and then fall and x* is a stable interior rest point. Then 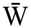 increases on [x*, x_opt_], where x_opt_ = 1 if Δb_n−1_ ≥ c/n and otherwise x_opt_ is the unique point above x* with B(x_opt_) = c/n; in particular 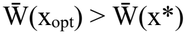.

*Proof*. By P4, B rises and then falls. At a stable interior rest point B(x*) = c and β′(x*) ≤ 0, so x* lies where B falls, and B keeps falling on [x*, 1], from c down to B(1) = Δb_n−1_. By Theorem 1, 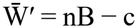 is positive as long as B > c/n, which holds on [x*, x_opt_). ∎

In the baseline example (n = 20, h = 0.4, s = 10, c = 0.03) the stable mixture is at x* = 0.713, where 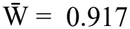 and 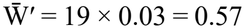. Because Δb_19_ = 0.00163 exceeds c/n = 0.0015, the mean fitness is highest with producers only, at 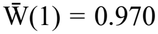, which is 5.8% higher than at the stable mixture (Figure 1b). The condition that the benefit never decreases is needed in Corollary 1: with n = 6, c = 0.3 and increments −2, −1, 0.5, 1, 0.5 and −1, which rise and then fall, there is a stable mixture at x* = 0.729, but the mean fitness is highest with no producers (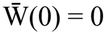, against −1.85 at x* and at most −1.78 above it).

**Fig. 1.**
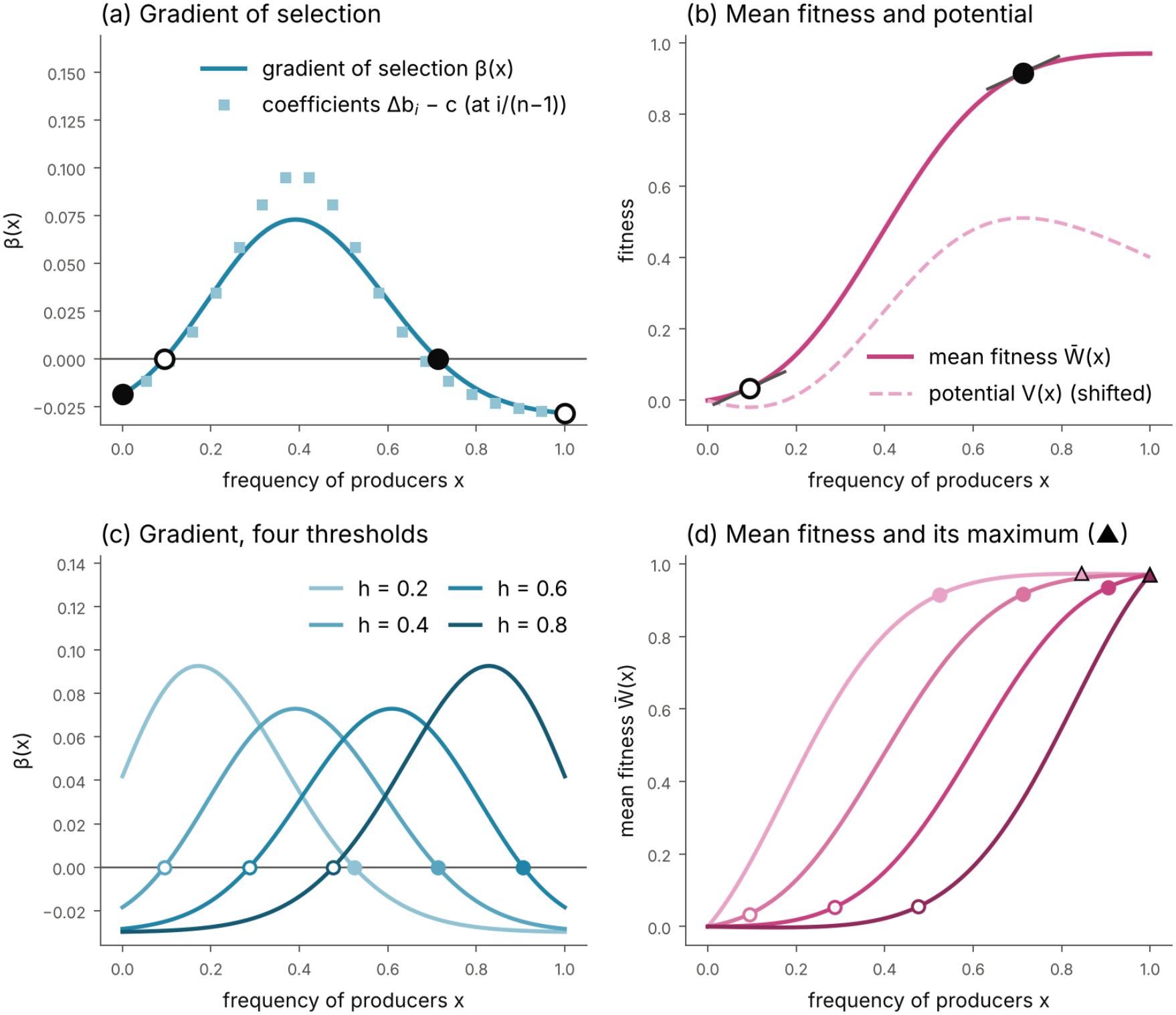
(a) Gradient of selection β(x) (line) and its Bernstein coefficients d_i_ (squares, plotted at i/(n − 1)) for the baseline example; filled circles are stable rest points, open circles unstable. (b) Mean fitness 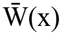 and the potential V(x) of Corollary 2 (shifted to start at the same value). The short magenta segments have slope (n − 1)c = 0.57: at both interior rest points the mean fitness is still rising. (c) The gradient of selection for four thresholds (n = 20, s = 10, c = 0.03), with its rest points: only a stable mixture for h = 0.2, a tipping point and a stable mixture for h = 0.4 and 0.6, only a tipping point for h = 0.8. (d) Mean fitness in the same four games; triangles mark its maximum, which lies above every interior rest point (Corollary 1).

In short, with a constant cost selection climbs the potential V, not the mean fitness. Every mixed equilibrium sits on a rising stretch of mean fitness, so the population would always do better with more producers than selection maintains.

## 5 The shape of the gains from the shape of the benefit

Proposition 2 needs gains that rise and then fall. This section shows that every S-shaped benefit produces them, locates their peak exactly for symmetric benefits such as the logistic, and turns Proposition 2 into an explicit classification for any S-shaped benefit.

### Lemma 2

**(increments of an S-shaped benefit)**. Let φ be differentiable on an interval I, with φ′ increasing up to a point p and decreasing afterwards. Then for every step e > 0 the increments F(t) = φ(t + e) − φ(t) increase for t ≤ t* and decrease for t ≥ t*, for some t* ∈ [p − e, p]; in particular the sequence F(ke), k = 0, 1, 2, …, rises to a peak and then falls. If φ′ is strictly monotone on each side of p, so is F on each side of t*.

*Proof*. F′(t) = φ′(t + e) − φ′(t). If t + e ≤ p both points lie where φ′ rises and F′(t) ≥ 0; if t ≥ p both lie where φ′ falls and F′(t) ≤ 0. For p − e < t < p, φ′(t + e) does not increase and φ′(t) does not decrease as t increases, so F′ does not increase and changes sign at most once. ∎

With e = 1/n and φ the continuous profile of the benefit, the increments are Δb_i_ = F(i/n), so any benefit with a single inflection point (logistic, Hill functions with exponent at least 1, cumulative normal) gives gains d_i_ = Δb_i_ − c that rise and then fall. For the logistic benefit the peak can be located exactly.

### Proposition 3

**(symmetric S-shaped benefits)**. Let φ′ be defined on the whole real line, symmetric about a point p and strictly decreasing in |z − p|, as for the logistic benefit (p = h) and the cumulative normal; let n ≥ 2 and put i* = np − ½. (a) Δb_i_ depends on i only through |i − i*| and strictly decreases as |i − i*| grows; so the increments rise strictly up to the integer nearest to i* (clamped to 0, …, n − 1) and fall strictly afterwards, with a tie between two neighbours when i* is a half-integer. (b) Δb_0_ < Δb_n−1_ if and only if p > ½, and Δb_0_ = Δb_n−1_ if and only if p = ½.

*Proof*. Δb_i_ is φ′ integrated over the window [i/n, (i + 1)/n], whose centre lies at distance |i + ½ − np|/n = |i − i*|/n from p. Mirror-image windows have equal integrals by symmetry, and by Lemma 2 (with t* = p − e/2, the point where φ′(t + e) = φ′(t)) the integral strictly decreases as a window moves away from p on either side. This is (a). For (b), compare the distances of the first and last windows: (np − ½)^2^ − (n − ½ − np)^2^ = n(n − 1)(2p − 1), whose sign is that of p − ½; a larger distance means a smaller increment. ∎

Archetti (2013, 2018) described the increments of the logistic benefit as rising for i < h (in its units, i < nh); Proposition 3 puts the peak at nh − ½, and the difference matters for the case boundaries in small groups. Write 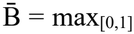 B for the largest value of the benefit part of the gradient. By P1, 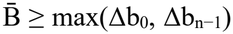, and when B rises and then falls (P4), equality holds exactly when B is monotone.

### Theorem 2

**(complete classification for S-shaped benefits)**. Let b(j) = φ(j/n), where φ′ increases strictly up to a point and decreases strictly afterwards, let n ≥ 2, and let c differ from Δb_0_, Δb_n−1_ and 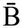. Exactly one of the following holds.

1. 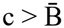: no interior rest point; x = 0 attracts every x < 1 (producers are lost).
2. 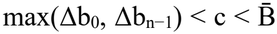: two interior rest points x_L_ < x_R_, x_L_ unstable and x_R_ stable; x = 0 is also stable, and the outcome depends on whether the population starts above x_L_.
3. Δb_0_ < c < Δb_n−1_: one interior rest point, unstable; both pure populations are stable.
4. Δb_n−1_ < c < Δb_0_: one interior rest point, stable, attracting every x ∈ (0, 1).
5. c < min(Δb_0_, Δb_n−1_): no interior rest point; x = 1 attracts every x > 0 (non-producers are lost).

Case 2 occurs for some c if and only if Δb_1_ > Δb_0_ and Δb_n−2_ > Δb_n−1_; case 3 occurs for some c if and only if Δb_0_ < Δb_n−1_, and case 4 if and only if Δb_0_ > Δb_n−1_. If φ′ is symmetric about p as in Proposition 3 (for the logistic benefit p = h), these conditions read: case 3 if and only if p > ½, case 4 if and only if p < ½, and case 2 for some c if and only if 1 < np < n − 1.

*Proof*. By Lemma 2 the increments, and hence the gains d_i_ = Δb_i_ − c, rise and then fall, so Proposition 2 applies with 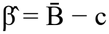, d_0_ = Δb_0_ − c and d_n−1_ = Δb_n−1_ − c; cases 1–5 are its cases rewritten. In cases 3–5, 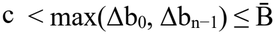, so 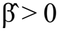 as required, and convergence of every solution to a rest point follows from Corollary 2. Case 2 needs 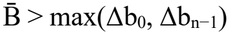, that is, an interior maximum of B. By Lemma 1, B′(0) = (n − 1)(Δb_1_ − Δb_0_) and B′(1) = (n − 1)(Δb_n−1_ − Δb_n−2_), and by P4 B has an interior maximum if and only if B′(0) > 0 > B′(1). Ties need no separate treatment: by Lemma 2 the increments are strictly monotone on each side of their peak, so Δb_1_ = Δb_0_ can only happen when these two straddle the peak; the increments then fall from i = 1 on, B′ ≤ 0 throughout and B is monotone. The same holds for Δb_n−2_ = Δb_n−1_. For symmetric φ′, Proposition 3(a) gives Δb_1_ > Δb_0_ if and only if |1 − i*| < |i*|, that is np > 1, and Δb_n−2_ > Δb_n−1_ if and only if np < n − 1; Proposition 3(b) gives the conditions on p. ∎

Proposition 2 (Peña et al. 2014) already covers any gains that rise and then fall. Theorem 2 adds that every S-shaped benefit produces such gains, states when each case can occur, and gives the conditions explicitly for symmetric benefits. It applies to Hill functions with exponent above 1 and to the cumulative normal as well as to the logistic. For the logistic benefit it is the classification of Archetti (2013, Figure 1; 2018, Figure 3) with the boundaries made exact and the conditions h > ½ and h < ½ proved rather than observed. Figure 2b maps the five cases for n = 20 and s = 10; the boundary between cases 3 and 4 is the vertical line h = ½.

**Fig. 2.**
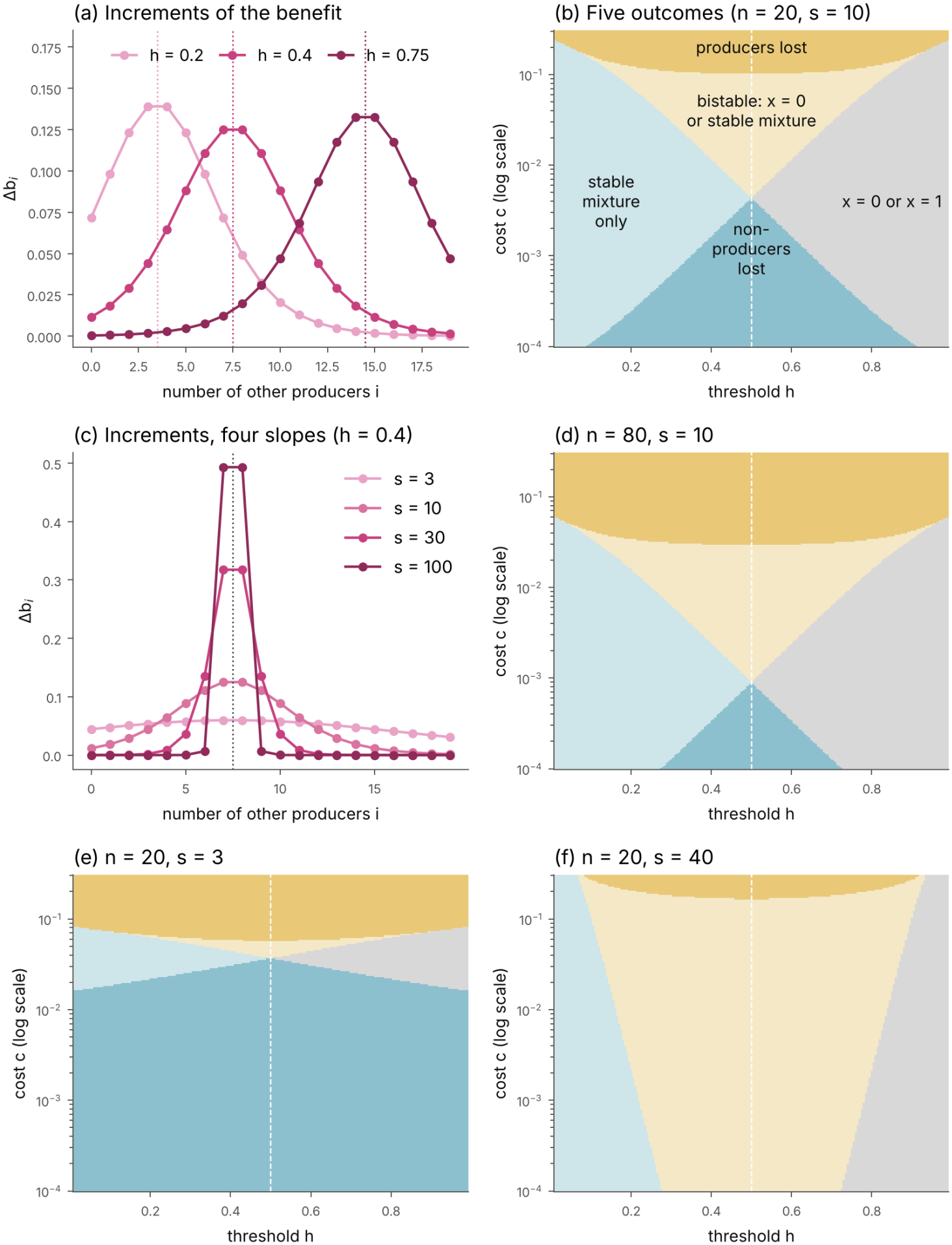
(a) Increments Δb_i_ of the logistic benefit (n = 20, s = 10) for three thresholds; dotted lines mark nh − ½, where Proposition 3 places the peak. (b) The five cases of Theorem 2 in the plane of threshold h and cost c (log scale), computed by counting rest points numerically: gold, producers lost (case 1); yellow, bistable (case 2); grey, both pure populations stable (case 3); cyan, stable mixture only (case 4); blue, non-producers lost (case 5). (c) The increments for four slopes (n = 20, h = 0.4): the peak stays at nh − ½ and sharpens as s grows. (d–f) The five cases as in b, with the same colours, for a larger group (n = 80, s = 10), a gentle benefit (n = 20, s = 3) and a steep one (n = 20, s = 40). A larger group lowers the costs at which producers persist; with a gentle benefit non-producers are lost over most of the plane; with a steep one the bistable case fills the space between a stable mixture only (low thresholds) and two stable pure populations (high thresholds).

**Fig. 3.**
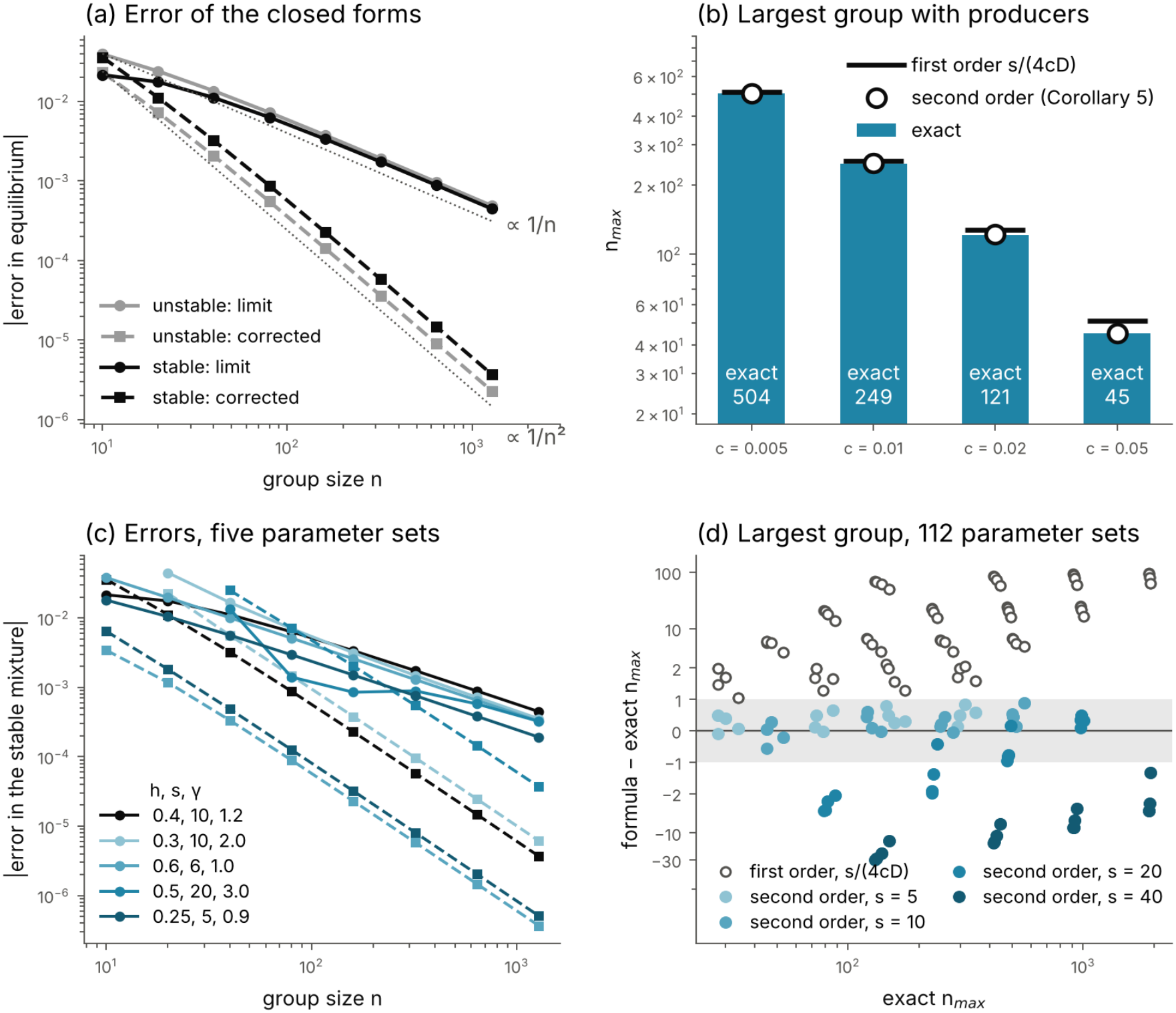
(a) Error of the limit formula x_0_ (circles) and of the corrected formula of Corollary 4 (squares) for the tipping point (grey) and the stable mixture (black), against group size, with c = 1.2/n, h = 0.4, s = 10; dotted lines have slopes −1 and −2. (b) Largest group size with a mixed equilibrium for h = 0.4 and s = 10: exact (bars), first-order rule s/(4cD) (lines) and second-order formula of Corollary 5 (circles), for four costs (log scale). (c) Errors for the stable mixture with five parameter sets (h, s, γ; c = γ/n): limit formula (circles, solid) and corrected formula (squares, dashed). For n ≥ 80 the fitted slopes are −0.96 to −1.08 and −1.90 to −1.99, except for the limit formula with h = 0.5, s = 20 and γ = 3, whose error changes sign between n = 80 and 160. (d) Largest group with a stable mixture in 112 parameter sets (h = 0.2 to 0.8; s = 5, 10, 20, 40; c = 0.005 to 0.05): the first-order rule (open circles) and the formula of Corollary 5 (filled, by slope) minus the exact value; the band is ±1. Corollary 5 is within one in all 56 sets with s ≤ 10 and in 16 of the 28 with s = 20; with s = 40 it is too low by 1.3 to 30.

In short, an S-shaped benefit always produces gains that rise and then fall, and for the logistic benefit the peak sits at nh − ½. The five possible outcomes are fixed by comparing the cost with three numbers: the first increment, the last increment and the maximum of B.

## 6 Large groups

Archetti (2013, 2018) located the equilibria in large groups by treating the gradient of selection as b′(x)/n and solving b′(x) = cn in closed form (Archetti 2013, Eq. 5; 2018, Eqs. 20–24), and showed in figures that the error shrinks with n. This section proves that the closed forms are correct to first order, gives the next term, and derives the largest group in which producers can persist.

### Lemma 3

**(the gradient is the derivative of a Bernstein polynomial)**. If b(j) = φ(j/n) for a function φ on [0, 1], then nB(x) = (B_n_φ)′(x) and 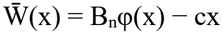. *Proof*. Lemma 1 with m = n and a_j_ = φ(j/n), and the first identity of Theorem 1. ∎

So the mean fitness is exactly the Bernstein polynomial of the benefit profile minus the cost, and the rest points solve (B_n_φ)′(x) = nc. For the logistic benefit φ does not depend on n (Section 2), and the natural scaling for large groups keeps γ = nc fixed: the cost of producing is compared with the benefit one producer adds, which is of order 1/n.

### Theorem 3

**(equilibria in large groups)**. Let φ have three continuous derivatives on [0, 1], fix γ > 0 and put c = γ/n. Let x_0_ ∈ (0, 1) satisfy φ′(x_0_) = γ and φ″(x_0_) ≠ 0. Then there are δ > 0 and N such that for every n ≥ N the dynamics have exactly one interior rest point x_n_ in (x_0_ − δ, x_0_ + δ); it is stable if φ″(x_0_) < 0 and unstable if φ″(x_0_) > 0; and

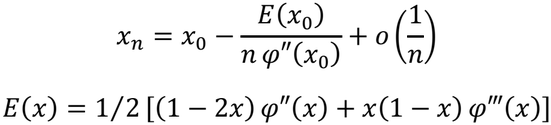

*Proof*. By Lemma 3, nβ = G_n_ with G_n_ = (B_n_φ)′ − γ. By P5, G_n_ → G = φ′ − γ and G_n_′ = (B_n_φ)″ → φ″ uniformly on [0, 1]. Choose δ so that |φ″| ≥ κ > 0 on [x_0_ − δ, x_0_ + δ]; then G(x_0_ − δ) and G(x_0_ + δ) have opposite signs. For large n, G_n_ takes values of the same opposite signs at the two ends and G_n_′ has the sign of φ″ throughout the interval, so G_n_ has exactly one root there, simple, and β′ = G_n_′/n has the sign of φ″, which gives the stability. By Floater’s theorem (P5), G_n_ = G + E/n + o(1/n) uniformly. At x_n_ this reads 0 = φ′(x_n_) − γ + E(x_n_)/n + o(1/n), and φ′(x_n_) − γ = φ″(ξ_n_)(x_n_ − x_0_) for some ξ_n_ between x_0_ and x_n_. Since x_n_, ξ_n_ → x_0_ and E is continuous, x_n_ − x_0_ = −E(x_0_)/(nφ″(x_0_)) + o(1/n). ∎

With more smoothness (for example φ⁗ Lipschitz, as for the logistic benefit), quantitative Voronovskaya-type estimates (Gonska, Heilmann & Raşa 2009) bound the remainder by a constant times 1/n^2^; with four continuous derivatives alone, the elementary argument gives order n^−3/2^. Figure 3a shows the order 1/n^2^ for the logistic benefit.

### Corollary 4

**(closed forms for the logistic benefit)**. For the logistic benefit, φ′ = sℓ(1 − ℓ)/D, so φ′(x_0_) = γ has solutions in (0, 1) only if γ ≤ s/(4D); for γ < s/(4D) they are

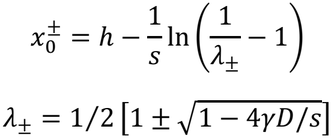

where x_0_^+^ (ℓ > ½, past the inflection) is the stable mixture and x_0_^−^ the unstable tipping point; a solution counts only if it lies in (0, 1). At γ = s/(4D) the two coincide at x_0_ = h, where φ″ = 0 and Theorem 3 does not apply. The corrected positions are

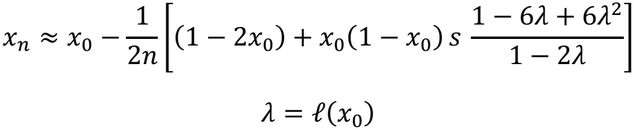

*Proof*. φ″ = s^2^ℓ(1 − ℓ)(1 − 2ℓ)/D and φ‴ = s^3^ℓ(1 − ℓ)(1 − 6ℓ + 6ℓ^2^)/D; solve the quadratic for ℓ and substitute into Theorem 3. ∎

With D = 1 (benefit not normalised) and γ = cn, x_0_^±^ is exactly Archetti’s (2018) Eqs. 21–22, the same approximation as Eq. 5 of Archetti (2013), whose error is therefore of order 1/n. For n = 20, h = 0.4, s = 10 and γ = 1.2 (c = 0.06), the limit formula misplaces the tipping point and the stable mixture by 0.024 and 0.018, and the corrected formula by 0.0073 and 0.011; at n = 320 the errors are 0.0019 and 0.0017 against 0.000036 and 0.000058.

### Corollary 5

**(largest group with producers)**. Let φ have three continuous derivatives, and let φ′ have a unique maximum φ′_max_ on [0, 1], at an interior point x_p_. Write 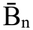 for 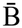 in groups of n. A stable interior rest point exists only if 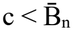 (Theorem 2), and 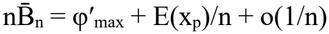, with E as in Theorem 3. Hence, for all small enough c, the group sizes with 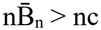 form an initial segment n = 2, …, n_max_(c), and n_max_(c) lies within one of the crossing point

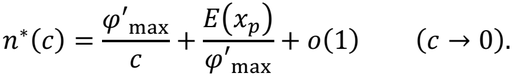

For the logistic benefit with 0 < h < 1, x_p_ = h, φ′_max_ = s/(4D) and E(h) = −s^3^h(1 − h)/(16D), so n*(c) = s/(4cD) − s^2^h(1 − h)/4 + o(1), and the largest group with a stable mixture is within one of this value.

*Proof*. Write 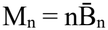, the maximum of (B_n_φ)′ = φ′ + E/n + o(1/n) (P5, uniformly on [0, 1]). Evaluating at x_p_ gives M_n_ ≥ φ′_max_ + E(x_p_)/n + o(1/n). Conversely, let y_n_ maximise (B_n_φ)′; then M_n_ ≤ φ′_max_ + E(y_n_)/n + o(1/n), and y_n_ → x_p_ because (B_n_φ)′ → φ′ uniformly and x_p_ is the unique maximiser of φ′; since E is continuous, M_n_ ≤ φ′_max_ + E(x_p_)/n + o(1/n). Now put f(n) = M_n_ − nc. For each fixed n, M_n_ > 0, so f(n) > 0 for all n below any fixed bound once c is small. For n ≥ φ′_max_/(2c), the expansion gives f(n + 1) − f(n) = −c + O(1/n^2^) + o(1/n) = −c[1 + o(1)], so f decreases through zero exactly once, near the root n* of φ′_max_ + E(x_p_)/n = nc; and f(n) < 0 for n ≥ 2φ′_max_/c. So the admissible n form an initial segment ending within one of n*. Solving, n* = φ′_max_/c + E(x_p_)/(n*c) + o(1/(n*c)) = φ′_max_/c + E(x_p_)/φ′_max_ + o(1). For the logistic benefit φ″(h) = 0 and φ‴(h) = −s^3^/(8D), so E(h) = h(1 − h)φ‴(h)/2. ∎

For h = 0.4 and s = 10 the first-order rule s/(4cD) gives 255, 128 and 51 for c = 0.01, 0.02 and 0.05, and the second-order formula 249.2, 121.6 and 45.0, against exact values of 249, 121 and 45 (Figure 3b). Over 16 combinations of h, s and c the second-order formula was within one of the exact value in 15 and within two in all (over the 112 combinations of Figure 3d, which include steeper benefits, in all 56 with s ≤ 10 and in 16 of 28 with s = 20; with s = 40 the formula was too low by 1.3 to 30, the costs being then too large for an expansion in small c), whereas the first-order rule was off by up to 14.

In short, the mean fitness is the Bernstein polynomial of the benefit profile, and the rest points solve (B_n_φ)′ = nc. Archetti’s (2018) closed forms are the first term of an expansion in 1/n; adding the second term makes them accurate to order 1/n^2^, and the same expansion bounds the group size above which producers cannot persist.

## 7 The threshold limit

When the benefit is very steep it behaves like a switch: nothing below a threshold number of producers, everything above it. Theorem 3 does not apply, because the profile is not smooth, and Archetti (2018) used a separate step-function approximation (its Eqs. 25–27). Here the gradient turns out to be exactly a binomial probability, which gives closed forms in small groups and a sharp asymptotic law in large ones.

### Proposition 4

**(threshold benefit)**. Let b(j) = 0 for j < k and b(j) = 1 for j ≥ k, with 1 ≤ k ≤ n, and 0 < c < 1. Then Δb_i_ = 1 if i = k − 1 and 0 otherwise, so

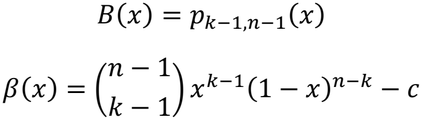

If k = 1 (one producer suffices), the only interior rest point is x* = 1 − c^1/(n−1)^, and it is stable and attracts every x ∈ (0, 1). If k = n (all must produce), the only interior rest point is 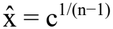, and it is unstable. If 2 ≤ k ≤ n − 1, x = 0 is stable and x = 1 unstable, B rises and then falls with its maximum at x_m_ = (k − 1)/(n − 1), and there are two interior rest points, the upper one stable, if c < M_n,k_ = p_k−1,n−1_(x_m_), and none if c > M_n,k_ (if c = M_n,k_ there is one, at x_m_, and it is semi-stable). Finally, if 0 < h < 1 and nh is not an integer, the logistic benefit converges to the threshold benefit with k = ⌊nh⌋ + 1 as s → ∞, and B converges uniformly on [0, 1].

*Proof*. The increments are immediate, and B follows from the definition. For k = 1 and k = n, B = (1 − x)^n−1^ and B = x^n−1^ are strictly monotone; solve B = c. For 2 ≤ k ≤ n − 1, d_0_ = d_n−1_ = −c < 0 (Proposition 1) and the gains rise and then fall, so Proposition 2 applies with 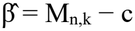; the maximiser follows from B′ = 0. As s → ∞, ℓ(j/n) → 1 for j/n > h and → 0 for j/n < h, so b(j) converges for each of the finitely many j, and B, a fixed polynomial combination of the b(j), converges uniformly. ∎

The case k = 1 is the volunteer’s dilemma; for n = 10 and c = 0.2 the stable mixture is at x* = 1 − 0.2^1/9^ = 0.164. For 2 ≤ k ≤ n − 1, the qualitative picture (selection against producers at both ends, and an unstable and a stable interior rest point when the cost is small) was found by Cohen & Eshel (1976) for fig wasp males that tunnel out of the fig, with a cost that multiplies fitness. When nh is an integer the limit of b(nh) is ½ and the limit has two half-steps, which Proposition 2 handles in the same way.

### Theorem 4

**(large threshold groups)**. Let k = k_n_ with x_m_ = (k_n_ − 1)/(n − 1) → κ ∈ (0, 1), fix γ ∈ (0, 1) and put 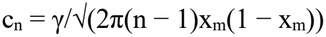. Then for all large n there are exactly two interior rest points,

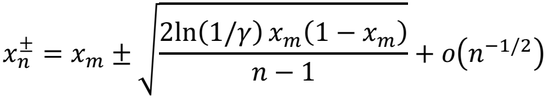

the upper one stable and the lower one unstable. Moreover 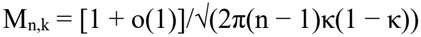.

*Proof*. Write N = n − 1 and 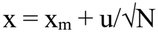. By the local de Moivre–Laplace theorem (Feller 1968, Ch. VII), uniformly for |u| ≤ A,

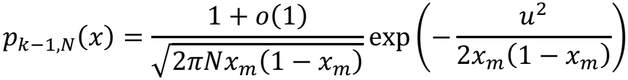

Setting this equal to c_n_ gives exp(−u^2^/(2x_m_(1 − x_m_))) = γ[1 + o(1)], whose solutions are 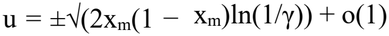. Choosing A larger than these values, B < c_n_ at |u| = A for large n, and B decreases away from x_m_ (Proposition 4), so there are no other roots. Stability follows from Proposition 4, and u = 0 gives M_n,k_. ∎

### The Bernstein envelope

Threshold games have a long history. In economics they are participation games, in which contributing pays only if one is pivotal (Palfrey & Rosenthal 1984); in evolutionary biology they explain the coexistence of producers and non-producers without assortment (Bach et al. 2006; Archetti 2009a, 2009b; Pacheco et al. 2009; Souza et al. 2009; Archetti & Scheuring 2011, 2012). Proposition 4 shows that B is exactly the probability that a producer is pivotal, and that producers can persist only if the cost is below its peak M_n,k_. Archetti (2018, p. 10) noted that this peak coincides with the envelope of the Bernstein basis, whose limit was asked for by Mabry (2003) and given by Mabry & Ábrego (2004). The results below make the remark precise: they give bounds valid in every group, prove the monotonicity that Corollary 6 needs, and recover a result obtained independently, by other methods, by De Jaegher (2020). The envelope of the Bernstein basis of degree m is Ψ_m_(x) = max_0≤i≤m_ p_i,m_(x), and Mabry & Ábrego (2004) showed that, for every x ∈ (0, 1),

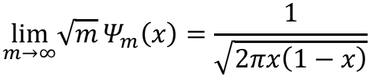

#### Lemma 4

**(the peak is the envelope)**. For 1 ≤ k ≤ n, with x_m_ = (k − 1)/(n − 1),

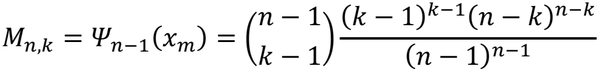

*Proof*. By Proposition 4, p_k−1,n−1_ attains its maximum at x_m_. At x = i/m the binomial distribution with m trials has mode i, so p_i,m_(i/m) ≥ p_j,m_(i/m) for every j, that is, Ψ_m_(i/m) = p_i,m_(i/m). Take m = n − 1 and i = k − 1; the closed form follows by substitution. ∎

The closed form was given by De Jaegher (2020). Lemma 4 says that the largest cost at which producers can persist in a threshold game is read off the envelope of the Bernstein basis at the lattice point (k − 1)/(n − 1). The asymptotic law of Theorem 4 is then the limit of the envelope, and Robbins’ (1955) form of Stirling’s formula turns it into an inequality valid in every group.

#### Lemma 5

**(bounds in every group)**. For 2 ≤ k ≤ n − 1, with m = n − 1 and i = k − 1,

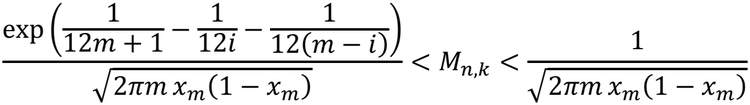

*Proof*. By Robbins (1955), 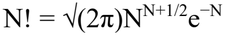 exp(r_N_) with 1/(12N + 1) < r_N_ < 1/(12N). Substituting into Lemma 4 gives 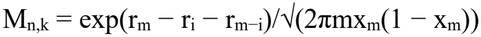. Since i ≤ m − 1, r_m_ < 1/(12m) < 1/(12i + 1) < r_i_, which gives the upper bound; the other side of Robbins’ bounds gives the lower bound. ∎

The bounds are close even in small groups: for (n, k) = (20, 8), (100, 40) and (1,000, 400), the lower bound, the exact value and the upper bound are 0.18701, 0.18701 and 0.18973; 0.08184, 0.08184 and 0.08206; and 0.02576, 0.02576 and 0.02577.

#### Lemma 6

**(the peak falls with group size)**. Let 2 ≤ k ≤ n − 1 and k′ ∈ {k, k + 1}. Then M_n+1,k′_ < M_n,k_. Hence, for any threshold rule k = k_n_ with k_n+1_ − k_n_ ∈ {0, 1}, which includes k = round(κn) with 0 < κ < 1 and k = ⌊nh⌋ + 1, the peak M_n,k_ does not increase with n, and it decreases strictly once 2 ≤ k_n_ ≤ n − 1.

*Proof*. For k′ = k: p_k−1,n_(x)/p_k−1,n−1_(x) = n(1 − x)/(n − k + 1), which equals 1 at x = (k − 1)/n, the maximiser of p_k−1,n_. Hence M_n+1,k_ = p_k−1,n_((k − 1)/n) = p_k−1,n−1_((k − 1)/n) < M_n,k_, because p_k−1,n−1_ has its unique maximum at (k − 1)/(n − 1) ≠ (k − 1)/n. For k′ = k + 1, the symmetry p_i,m_(x) = p_m−i,m_(1 − x) gives M_n,k_ = M_n,n−k+1_, so M_n+1,k+1_ = M_n+1,n−k+1_ < M_n,n−k+1_ = M_n,k_, by the first case with the threshold n − k + 1 ≥ 2. If k_n_ = 1 or k_n_ = n, then M_n,k_ = 1, its largest possible value. ∎

A numerical check found no exception in 445,000 steps along random threshold rules and along k = round(κn) for nine values of κ and n up to 5,000 (Table 2).

**Table 2.** Independent checks of the results. Each claim was checked by a computation that does not use it; the last column gives the outcome. Rest points were found by certified root isolation throughout, and random parameters were drawn uniformly over the ranges shown.

| Claim | Independent check | Outcome |
|---|---|---|
| Theorem 1 (mean-fitness identity) | Finite-difference derivative of W̄ against nB − c at 6,000 points in 300 random games (n 2–59, h −0.3 to 1.3, s 0.5–40, c 0–0.3) | Largest difference 2.0 × 10<sup>−9</sup>, the finite-difference error |
| Corollaries 1 and 3 (mean fitness at equilibria) | Mean fitness maximised on 20,001 grid points in 300 random games; compared with every stable interior rest point (168 games had one); and in 20,000 random games with a benefit that never decreases and arbitrary increments (n 3–39), compared with every interior rest point (22,508 in 11,270 games) | Maximiser never below the stable mixture or, in the second set, any interior rest point; smallest fitness gain 8.3 × 10<sup>−5</sup>; slope 0.57 = 19 × 0.03 at both rest points of the baseline |
| Proposition 3 (peak at nh − ½; rise then fall; Δb<sub>0</sub> < Δb<sub>n−1</sub> iff h > ½) | 4,000 random logistic benefits (n 2–149, h −0.5 to 1.5, s 0.05–80) in 60-digit arithmetic | 0 failures for each of the three statements |
| Theorem 2 (five cases) | Predicted case against the rest points and their stability in 800 random games | 800 of 800 agree |
| Theorem 2 for the logistic (case 2 iff 1 < nh < n − 1) | Interior maximum of B located numerically in 3,000 random benefits | 0 failures |
| Theorem 2 for any S-shaped benefit (case 2 iff Δb<sub>1</sub> > Δb<sub>0</sub> and Δb<sub>n−2</sub> > Δb<sub>n−1</sub>) | 1,200 random Hill and cumulative-normal benefits (n 3–49): case predicted from the increments against exact rest points; increments in 50-digit arithmetic | 1,200 of 1,200 agree (in one the interior maximum of B exceeds the last gain by less than 10<sup>−9</sup> and was confirmed from the sign of B′(1)) |
| Theorem 3 and Corollary 4 (large groups) | Exact rest points for n = 10 to 1,280 with c = 1.2/n | Error of the limit formula halves as n doubles; error of the corrected formula falls about fourfold (Figure 3a) |
| Corollary 5 (largest group, smooth benefit) | Exact n<sub>max</sub> by bisection on n | First order: 249, 121, 45 against 255, 128, 51 for c = 0.01, 0.02, 0.05. Second order, 16 cases (h 0.3–0.6, s 6–15, c 0.005–0.05): within 1 of exact in 15, within 2 in all; first order off by up to 14 (Figure 3b) |
| Proposition 4 (threshold limit) | Logistic benefit (n = 30, h = 0.41) against p<sub>12,29</sub> as s grows; volunteer's-dilemma closed form substituted back | Largest difference 0.013, 0.0040, 1.6 × 10<sup>−6</sup> and 0 for s = 50, 200, 1,000, 5,000; residual 2 × 10<sup>−16</sup> |
| Theorem 4 (large threshold groups) | Exact rest points for n = 25 to 3,200, κ = 0.4, γ = 0.3 | √n × error falls from 0.062 to 0.003 (lower) and from 0.019 to 0.0027 (upper) |
| Corollary 6 (largest group, threshold) | Exact n<sub>max</sub> by search over n | 266, 737, 1,658, 6,632 against 266.3, 737.8, 1,658.9, 6,632.5 |
| Lemmas 4–6 (envelope, bounds, monotonicity) | Lemma 4: Ψ<sub>n−1</sub>(x<sub>m</sub>) against M<sub>n,k</sub> for all 1 ≤ k ≤ n < 300. Lemma 5: both bounds for all 2 ≤ k ≤ n − 1, n ≤ 1,500. Lemma 6: M<sub>n,k</sub> along k = round(κn) for nine κ, n ≤ 5,000, and 400,000 random steps with k<sub>n+1</sub> − k<sub>n</sub> ∈ {0, 1} | Identity holds in 44,849 of 44,849 cases; bounds hold in 1,122,751 of 1,122,751; no increase in 445,000 steps |
| Approximation 1 (smooth to threshold) | Exact B̄<sub>n</sub> for h = 0.4, s ∈ {10, 30, 100, 300}, n ∈ {10, …, 1,000}; exact n<sub>max</sub> by bisection for s ∈ {10, 30, 100, 1,000}, c ∈ {0.01, 0.02, 0.05} | B̄<sub>n</sub> within 3.1% in 20 of 20; n<sub>max</sub> within 4.3% in 12 of 12 |
| Theorem 5 (fold normal form) | Exact rest points at c = B̄ − δ (h = 0.4, s = 10) against x̂ ∓ √(2δ/\|B″(x̂)\|) | At δ = 10<sup>−4</sup>: 0.38230 and 0.39986 against 0.38229 and 0.39985 |
| Proposition 6 and Conjecture 1 (monotone in n) | Exact rest points for every n up to the fold over a grid of h, s (3–100) and c (52,458 steps in n) | Stable mixture falls and tipping point rises in all but 278 steps; every exception has n < s/(2 ln 9), the condition of Conjecture 1 (Figure 5b) |
| Proposition 7 (derivative in h) | Finite differences of exact rest points at n = 800; signs at finite n in 1,122 cases | Agreement to about 10<sup>−3</sup> (e.g. 0.938 and 1.062 against 0.937 and 1.063 for h = 0.3, s = 10, γ = 1.2); sign agrees in 1,118 of 1,122 cases; counterexample to monotonicity at n = 100, s = 5, c = 0.017 (Figure 5a) |
| Theorem 6 (welfare-loss limit) | Exact loss at the stable mixture for n = 20, 80, 320 and 1,280 against L(γ) | 0.0426, 0.0479, 0.0496, 0.0500 against 0.0502 at γ = 0.5; L = 0.508 at the fold (Figure 6a) |
| Theorem 7 and Corollary 7 (explicit bound) | Bound against the true error at 300 random (x, n, h, s); enclosure against the true root for n = 10 to 1,280 | Formally verified in Lean 4 (Section 15); numerically, bound holds in 300 of 300 (median 8 times the true error); enclosure certified from n = 38, with radius 3–8 times the true distance (Figure 6b) |

### A fixed number of producers

If k stays fixed as groups grow, x_m_ → 0 and M_n,k_ tends to the mode of a Poisson distribution with mean k − 1, (k − 1)^k−1^e^−(k−1)^/(k − 1)!. This is close to 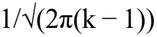, the envelope’s limit with mx_m_(1 − x_m_) → k − 1. By Lemma 6, producers can then persist in groups of every size if and only if the cost is at most this value: 0.368 (= e^−1^) for k = 2, 0.195 for k = 5 and 0.132 for k = 10. In the volunteer’s dilemma (k = 1; Archetti 2009a, 2009b), M_n,1_ = 1 in every group. Group size therefore limits the chance of being pivotal only when the threshold is an intermediate fraction of the group, and then it limits it as 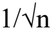.

#### Corollary 6

**(largest threshold group with producers)**. Let k = round(κn) with κ ∈ (0, 1), and fix c. A stable mixture exists in groups of n if and only if c < M_n,k_, and the largest such n satisfies n_max_(c) = [1 + o(1)]/(2πc^2^κ(1 − κ)) as c → 0. Moreover, the group sizes with mixed equilibria form an initial segment n = 2, …, n_max_(c), and every such n satisfies (n − 1)x_m_(1 − x_m_) < 1/(2πc^2^). *Proof*. A stable mixture exists if and only if c < M_n,k_ (Proposition 4); invert the asymptotic form of M_n,k_ in Theorem 4; Lemma 6 makes the set of such n an initial segment, and the upper bound of Lemma 5 gives the inequality. ∎

Corollary 6 contrasts sharply with Corollary 5. For a smooth benefit the largest group with producers grows like 1/c; for a threshold benefit it grows like 1/c^2^, because the gain of the pivotal producer falls only as 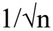. With κ = 0.4, the leading term plus one, 1 + 1/(2πc^2^κ(1 − κ)), gives 266, 738, 1659 and 6633 for c = 0.05, 0.03, 0.02 and 0.01, against exact values of 266, 737, 1658 and 6632. Theorem 4 replaces Archetti’s Eqs. 26–27 with a proved statement; Figure 4b compares it with the exact rest points.

**Fig. 4.**
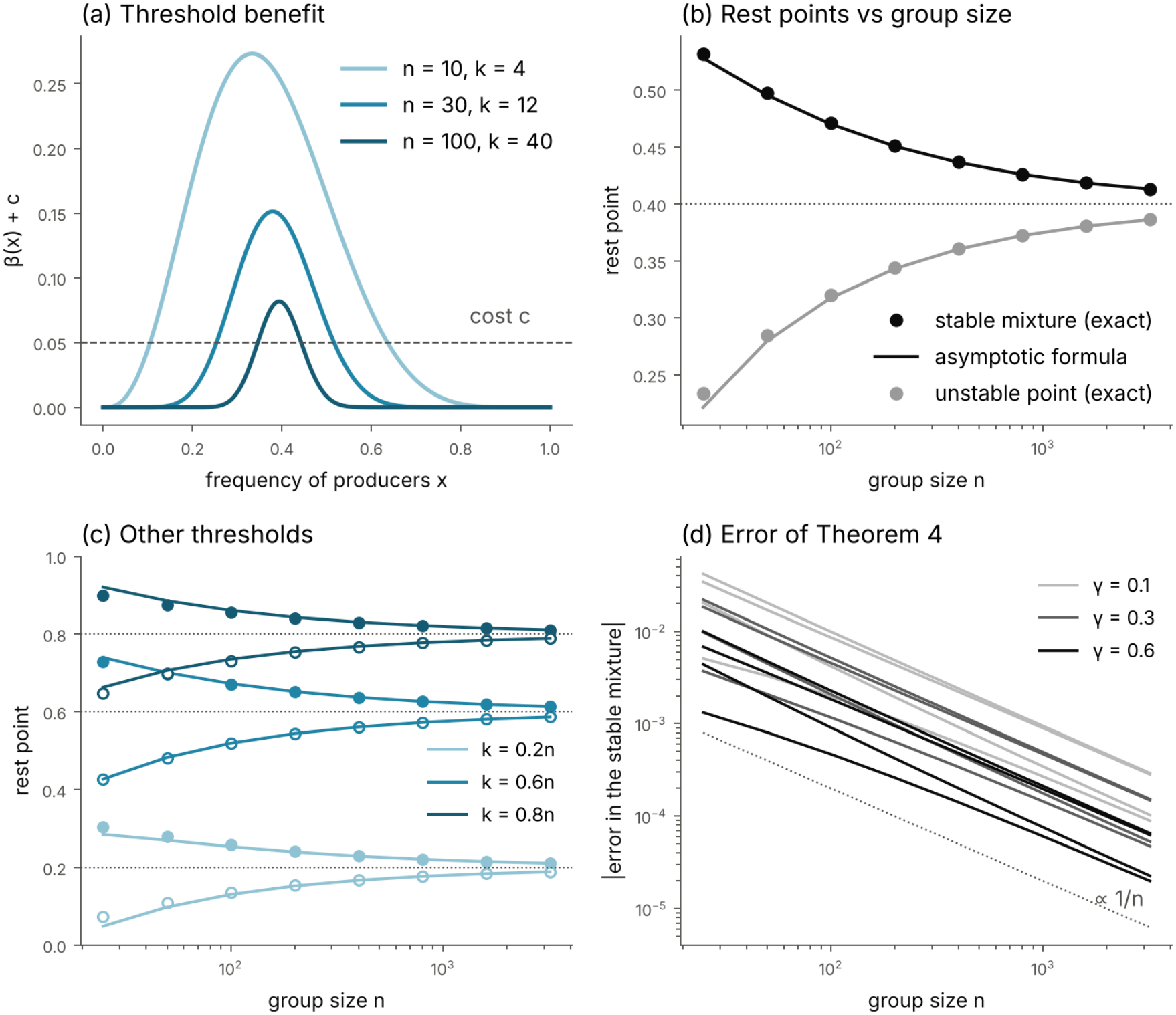
(a) For a threshold benefit, B(x) = β(x) + c is the binomial probability of exactly k − 1 producers among n − 1 (three group sizes, k = 0.4n); rest points are its crossings with the cost (dashed). (b) Exact rest points (circles) and Theorem 4 (lines) for k = 0.4n and 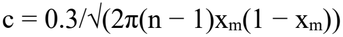. (c) The same for k = 0.2n, 0.6n and 0.8n; dotted lines mark k/n. (d) Error of Theorem 4 at the stable mixture for k = 0.2n, 0.4n, 0.6n and 0.8n and three scaled costs (the factor γ that is 0.3 in b); it falls as 1/n in all twelve cases (fitted slopes −0.92 to −1.06).

**Fig. 5.**
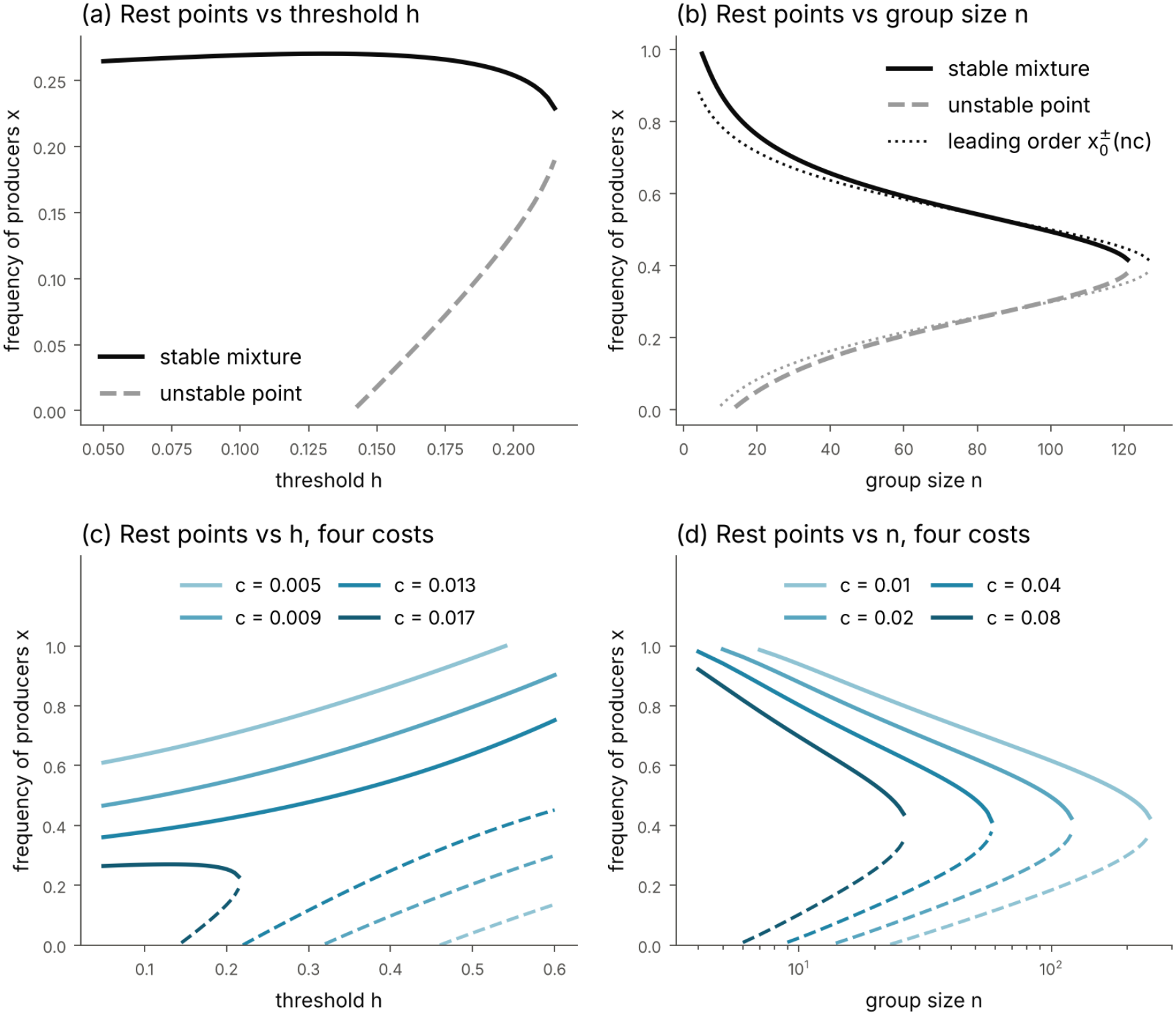
(a) Stable mixture (black) and tipping point (grey, dashed) against the threshold h, for n = 100, s = 5 and c = 0.017 (exact rest points). The stable mixture rises with h for small h but falls as h approaches the fold, against the claim of Archetti (2013); for h below about 0.14 there is no tipping point (case 4). (b) Stable mixture and tipping point against group size n for h = 0.4, s = 10 and c = 0.02 (exact, solid), with the leading-order positions x_0_^±^(nc) of Corollary 4 (dotted); both meet at the fold near n = 121. (c) As a, for four costs (n = 100, s = 5). With the three lower costs the stable mixture rises with h throughout, and with c = 0.005 it reaches x = 1 near h = 0.54; it falls before the fold only at the highest cost, which is close to the largest cost at which producers persist. (d) As b, for four costs (h = 0.4, s = 10; logarithmic scale of n): the stable mixture falls and the tipping point rises with group size until they meet; the largest groups with a stable mixture have 249, 121, 58 and 26 members for c = 0.01, 0.02, 0.04 and 0.08.

### The square-root law

M_n,k_ is the chance that a producer is pivotal, at the frequency most favourable to producers. Its decline as 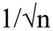 is Penrose’s (1946) square-root law for the chance that a single vote decides an election, a central result of the theory of voting power (Banzhaf 1965; Chamberlain & Rothschild 1981; Gelman et al. 2002). With a smooth benefit no single producer is pivotal: each adds an increment of order 1/n, which is why the largest group with producers grows as 1/c in Corollary 5 but as 1/c^2^ in Corollary 6. The two regimes are joined by a single formula.

#### Approximation 1

**(from smooth to threshold benefits)**. For the logistic benefit,

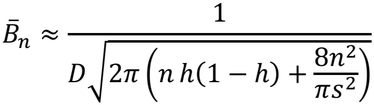

#### Derivation

B(x) = Σ_i_ p_i,n−1_(x)Δb_i_, with Δb_i_ ≈ φ′(i/n)/n. Replace Dφ′ by the normal density with the same area and the same peak, s/4, whose variance is 8/(πs^2^), and the binomial distribution of the fraction of producers among the others by the normal distribution with variance h(1 − h)/n, its value at the peak. B is then approximately the convolution of two normal densities divided by nD, whose peak is 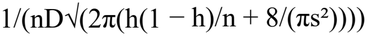.

The two terms are the two sources of spread around the threshold: chance in the composition of the group, and the width of the benefit’s rise. As s → ∞ the formula becomes the law of Theorem 4 (with n in place of n − 1), and as n → ∞ it becomes s/(4Dn), the leading term of Corollary 5. The two terms are equal at n_×_ = πs^2^h(1 − h)/8: below it group composition dominates and the threshold law applies; above it the smooth law applies. For h = 0.4, n_×_ is 9 for s = 10, 85 for s = 30, 942 for s = 100 and about 94,000 for s = 1,000. Setting 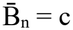 gives the largest group with producers,

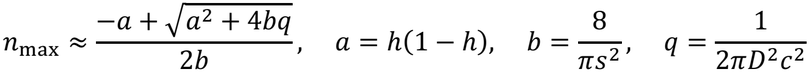

For h = 0.4, Approximation 1 was within 3.1% of the exact 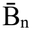 in all 20 combinations of s ∈ {10, 30, 100, 300} and n ∈ {10, 30, 100, 300, 1,000}, whereas the leading term of Corollary 5 was off by up to a factor of 30 and the law of Theorem 4 by up to a factor of 10. Its largest group was within 4.3% of the exact value in all 12 combinations of s ∈ {10, 30, 100, 1,000} and c ∈ {0.01, 0.02, 0.05}. For c = 0.01, the exact values are 249, 2,008 and 6,128 for s = 10, 100 and 1,000, against 251, 2,073 and 6,221 from Approximation 1, 249, 1,900 and a negative value from Corollary 5, and 6,633 from Corollary 6 in each case. Corollary 5 is accurate for shallow benefits and Corollary 6 for near-steps; Approximation 1 works across the range.

In short, with a threshold benefit the gradient of selection plus the cost is a binomial probability. Its peak shrinks like 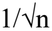, so the two equilibria close in on the threshold as groups grow, and producers can persist in groups up to a size that grows like 1/c^2^ rather than 1/c. Its peak is the envelope of the Bernstein basis, which gives bounds valid in every group and proves that the peak falls with group size; Approximation 1 joins the smooth and threshold limits.

## 8 Bifurcations

Theorem 2 lists the outcomes; this section describes how one outcome turns into another as the cost changes. There are only three ways, and each has a simple local form.

### Theorem 5

**(bifurcations of S-shaped games)**. Fix n and an S-shaped benefit as in Theorem 2, and let the cost c vary. (a) The phase portrait changes only at c = Δb_0_, c = Δb_n−1_ and 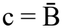; between these values every interior rest point is simple and moves smoothly with c without changing its stability. (b) If B has an interior maximum at 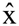 (case 2 occurs), then 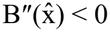, and at 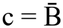 the tipping point and the stable mixture merge in a saddle-node (fold) bifurcation; for c slightly below 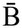,

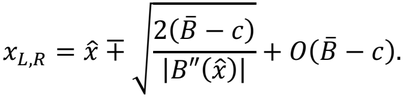

(c) At c = Δb_0_, provided Δb_1_ ≠ Δb_0_, an interior rest point passes through x = 0 and exchanges stability with it (a transcritical bifurcation); near c = Δb_0_ it lies at x ≈ (c − Δb_0_)/[(n − 1)(Δb_1_ − Δb_0_)], which lies in (0, 1) only on the side of Δb_0_ where c − Δb_0_ has the sign of Δb_1_ − Δb_0_. Symmetrically, at c = Δb_n−1_ an interior rest point passes through x = 1, at 1 − x ≈ (Δb_n−1_ − c)/[(n − 1)(Δb_n−1_ − Δb_n−2_)].

*Proof*. (a) The case of Theorem 2 is fixed by the signs of Δb_0_ − c, Δb_n−1_ − c and 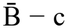. A rest point x is multiple only if B′(x) = 0, and by P4 B′ vanishes in (0, 1) only at 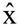, which is a rest point only when 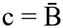. Simple roots move smoothly by the implicit function theorem, and the sign of β′ = B′ at them cannot change. (b) By Lemma 1 the coefficients of B′ are (n − 1)(Δb_i+1_ − Δb_i_), which change sign exactly once; by P2 B′ then has exactly one root in (0, 1), counted with multiplicity, so 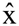 is a simple root of B′ and 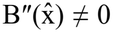, negative at a maximum. Expanding 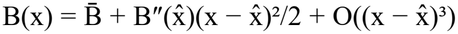 and solving B = c gives the formula. (c) B(0) = Δb_0_ and B′(0) = (n − 1)(Δb_1_ − Δb_0_) ≠ 0, so B = c has a root x(c) near 0 with x(c) = (c − Δb_0_)/B′(0) + O((c − Δb_0_)^2^), which crosses 0 at c = Δb_0_, exactly when the stability of x = 0 changes sign (Proposition 1). The case x = 1 is the same with B(1) = Δb_n−1_. ∎

In the (h, c) plane of Figure 2b the three bifurcation curves are c = Δb_0_(h), c = Δb_n−1_(h) and 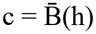. They meet at the points where two conditions hold at once: h = ½, where Δb_0_ = Δb_n−1_ and cases 3 and 4 touch, and nh = 1 or nh = n − 1, where the fold curve ends on a transcritical curve because the maximum of B reaches an end of [0, 1]. For n = 20, h = 0.4 and s = 10 the fold is at 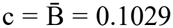 and 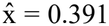, with 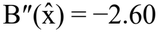; at 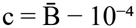 the exact rest points are 0.38230 and 0.39986 and the formula gives 0.38229 and 0.39985.

In short, outcomes change in only three ways: a tipping point and a stable mixture can appear or vanish together at the maximum of the gradient, or a rest point can enter or leave through one of the pure populations. Each has an explicit local formula.

## 9 How the equilibria move with the parameters

Archetti (2013) reported, from numerical solutions, that the stable frequency of producers falls with the cost and with group size and rises with the threshold. This section proves the first statement for every group size, the second for large groups, and shows that the third is true for the unnormalised benefit but fails for the normalised benefit close to the fold.

### Proposition 5

**(cost)**. Within any case of Theorem 2, the stable mixture decreases and the tipping point increases strictly as c increases, with dx/dc = 1/B′(x). *Proof*. Implicit differentiation of B(x) = c; B′ < 0 at a stable rest point and B′ > 0 at an unstable one (Theorem 5a). ∎

### Proposition 6

**(group size, large groups)**. Let b(j) = φ(j/n) with φ fixed and the cost c fixed. (a) The leading-order positions x_0_^±^(n), the solutions of φ′(x) = nc, satisfy dx_0_^±^/dn = c/φ″(x_0_^±^), and they merge at n = φ′_max_/c. (b) Let [γ_1_, γ_2_] be a closed interval below φ′_max_ on which both solutions of φ′(x) = γ lie in (0, 1). Then, as c → 0, the exact positions satisfy x_n+1_ − x_n_ = c/φ″(x_n_) + o(c) uniformly for nc in [γ_1_, γ_2_], so the stable mixture (φ″ < 0) falls and the tipping point (φ″ > 0) rises with every unit increase of n in that range. *Proof*. (a) is implicit differentiation of φ′(x) = nc, treating n as continuous. For (b), the proof of Theorem 3 uses only the uniform convergence in P5, so its expansion x_n_ = x_0_(nc) − E(x_0_(nc))/(nφ″(x_0_(nc))) + o(1/n) holds uniformly for nc in [γ_1_, γ_2_], where |φ″(x_0_)| is bounded away from 0. From n to n + 1 the leading term changes by c/φ″ + O(c^2^), the correction term by O(1/n^2^) = O(c^2^), and the remainder by o(1/n) = o(c), because n is of order 1/c. ∎

The exact statement for every n is harder, because n enters both the degree of the polynomial and the grid on which the benefit is sampled. Numerically, over n = 3–150, h = 0.1–0.9, s = 3–100 and c = 0.001–0.2, the stable mixture fell and the tipping point rose with every unit increase of n in all but 278 of 52,458 comparisons. Every exception had n < s/(2 ln 9). Since 2 ln 9/s is the width of the interval over which the logistic rises from 10% to 90% of its range, in those groups the benefit rises within less than one producer and is practically a step that falls between two grid points.

### Conjecture 1.

For the logistic benefit, whenever n ≥ s/(2 ln 9), that is, whenever the rise of the benefit from 10% to 90% spans at least one producer, the stable mixture in groups of n + 1 lies below that in groups of n and the tipping point lies above it. Without the condition the statement is false: for s = 60, h = 0.4 and c = 0.1 the stable mixture rises from 0.671 at n = 7 to 0.681 at n = 8.

### Proposition 7

**(threshold, large groups)**. For the logistic benefit with γ = nc fixed and 4γD/s < 1, the leading-order positions of Corollary 4 satisfy

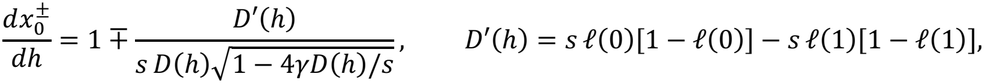

where the upper sign is the stable mixture. D′(h) is positive if and only if h < ½. Hence: with the unnormalised benefit b = ℓ (D fixed) both rest points move one-for-one with h; with the normalised benefit and h > ½ the stable mixture rises faster than h; with h < ½ it rises only while 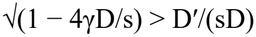, and falls closer to the fold. The tipping point behaves in the mirror-image way, falling near the fold when h > ½.

*Proof*. By Corollary 4, x_0_ = h + ln[λ/(1 − λ)]/s with λ(1 − λ) = q = γD/s. Then d ln[λ/(1 − λ)]/dλ = 1/q, dλ/dq = 1/(1 − 2λ) and dq/dh = qD′/D, so dx_0_/dh = 1 + D′/[sD(1 − 2λ)], and 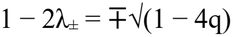. Differentiating D(h) = ℓ(1) − ℓ(0) with ∂ℓ/∂h = −sℓ(1 − ℓ) gives D′, which is positive if and only if 0 is closer to h than 1 is. ∎

So the statement of Archetti (2013) that the stable frequency of producers always rises with h holds for the unnormalised benefit in large groups, but not for the normalised benefit near the fold. For example, with n = 100, s = 5 and c = 0.017, the stable mixture is at 0.260, 0.254 and 0.242 for h = 0.19, 0.20 and 0.21. Proposition 7 also predicts the finite-n behaviour well: the predicted sign of dx_s_/dh agreed with the exact one in 1,118 of 1,122 random cases with n = 20–119. The effect of the steepness s is not monotone (Archetti 2013) and we give no general statement.

In short, a higher cost always lowers the stable frequency of producers, and larger groups lower it too; a higher threshold raises it, except when the cost is close to the point where cooperation collapses and the benefit is normalised.

## 10 What selection costs the population

Corollary 3 showed that a population at a stable mixture is below its best mean fitness. In large groups the size of the shortfall has a closed form, and it grows sharply as the cost approaches the point of collapse.

### Theorem 6

**(fitness lost at the stable mixture)**. Let b(j) = φ(j/n) with φ increasing, φ(0) = 0 and φ(1) = 1, let c = γ/n, and let x_0_^+^ be a stable leading-order position as in Theorem 3 (φ′(x_0_^+^) = γ, φ″(x_0_^+^) < 0), with stable mixtures x_n_ → x_0_^+^. Then, as n → ∞, 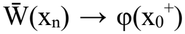 and 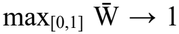, so the fitness lost by stopping at the stable mixture tends to

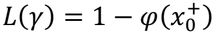

and for the logistic benefit

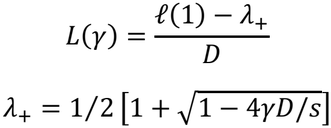

L increases with γ, and as γ approaches the fold value s/(4D) (for 0 < h < 1) it tends to [ℓ(1) − ½]/D = 1 − φ(h), the part of the benefit that lies beyond the inflection point, which is ½ for h = ½ and close to ½ for a steep benefit (0.51 for s = 10 and h = 0.4, but 0.57 for s = 10 and h = 0.2, and 0.74 for s = 3 and h = 0.2).

*Proof*. By Lemma 3, 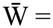. B_n_φ converges to φ uniformly (P5) and γx/n → 0, so max 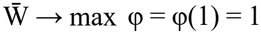, and 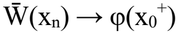 by continuity, since x_n_ → x_0_^+^ (Theorem 3). For the logistic benefit φ(x_0_^+^) = [ℓ(x_0_^+^) − ℓ(0)]/D = (λ_+_ − ℓ(0))/D by Corollary 4, which gives the formula; λ_+_ decreases in γ and tends to ½ at the fold. At the fold itself Theorem 3 does not apply, so the value there is a limit in γ; taking the limits in the other order gives the same number, because at the fold for finite n the merging rest point tends to h, the maximiser of φ′, and the loss tends to 1 − φ(h) = (ℓ(1) − ½)/D. ∎

Theorem 6 makes the tragedy of the commons quantitative. With h = 0.4 and s = 10, the population loses 5.0%, 13.6%, 27.0% and 38.3% of the attainable benefit for γ = 0.5, 1.2, 2.0 and 2.4, against exact shortfalls 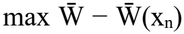 at n = 1,280 of 5.0%, 13.6%, 27.1% and 38.7%. Just before the fold (γ = s/(4D) = 2.55) the loss reaches 50.8%; just beyond it the stable mixture disappears, and a population that collapses to no producers loses everything. The shortfall therefore does not grow gradually to total loss: it reaches about half and then jumps (Fig. 6).

**Fig. 6.**
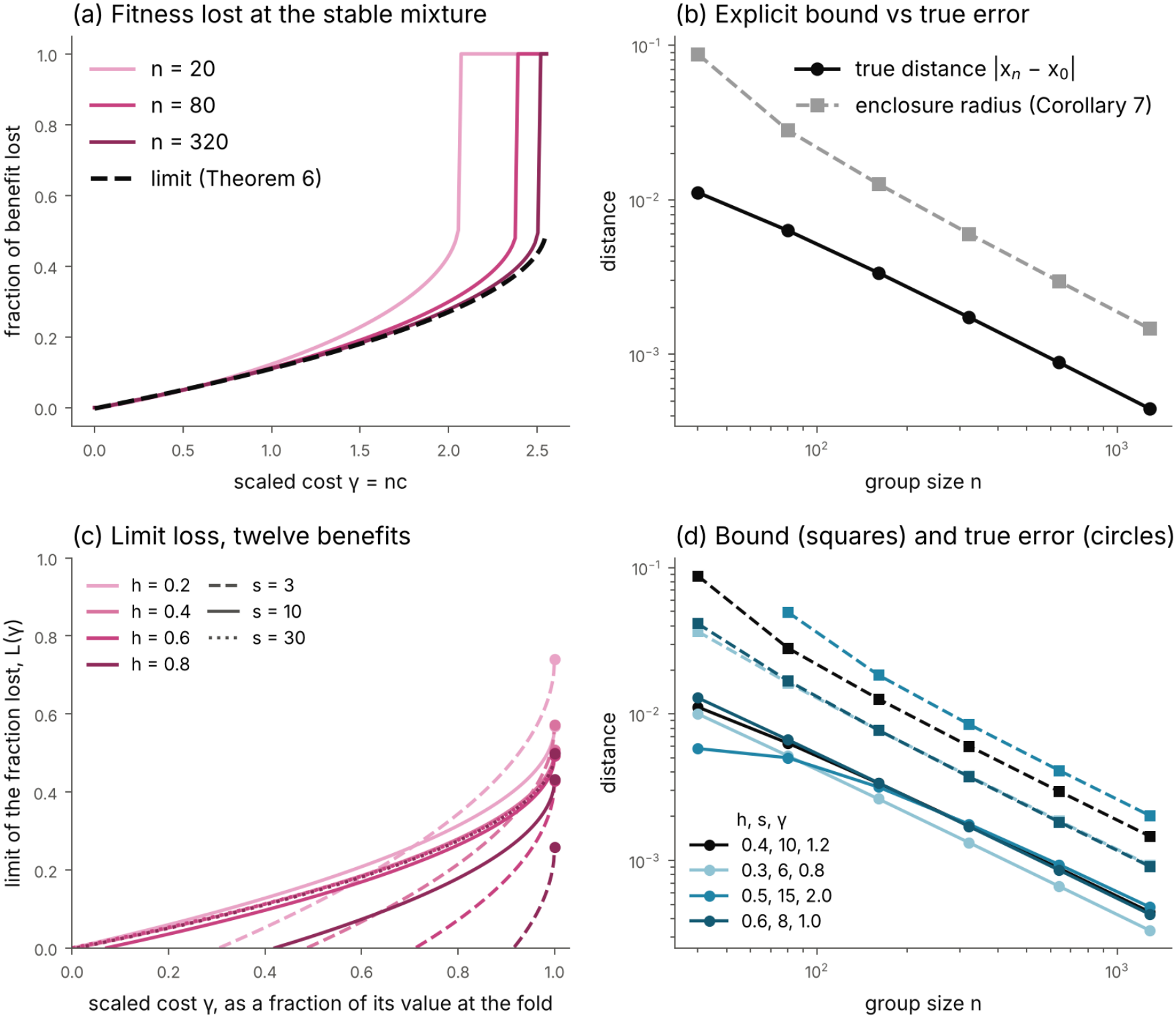
(a) Fraction of the attainable benefit lost at the stable mixture against γ = nc (h = 0.4, s = 10): exact for n = 20, 80 and 320 (solid) and the limit L(γ) of Theorem 6 (dashed), which ends near ½ at the fold; past the fold the population collapses to no producers and the loss is total. (b) True distance between the stable mixture and its leading-order position (circles) and the certified enclosure radius of Corollary 7 with r chosen optimally (squares), against n (c = 1.2/n, h = 0.4, s = 10); both fall as 1/n, and the enclosure is certified from n = 38. (c) The limit L(γ) for twelve benefits (h = 0.2 to 0.8; s = 3, 10, 30), against γ as a fraction of its value at the fold, s/(4D). Each curve starts where the stable mixture leaves x = 1 and ends at 1 − φ(h) (dots), which ranges from 0.26 to 0.74 and is within 0.01 of ½ for s = 30. (d) As b, with three further parameter sets (h, s, γ): circles, true distance; squares, certified radius. The stable mixture lies inside the enclosure in every case, the radius is 2 to 10 times the true distance, and the enclosure is certified from n = 38, 17, 70 and 24.

In short, in large groups the fitness lost at the stable mixture is 1 − φ(x_0_^+^), a simple function of the cost that rises to about half of the attainable benefit (for a steep benefit; in general, the part of the benefit that lies beyond the inflection point) just before cooperation collapses.

## 11 Explicit error bounds

Theorem 3 is a limit statement: it says nothing certain about any particular group size. Here an elementary argument gives an error bound with explicit constants, valid for every n, and with it a guaranteed interval for each equilibrium.

### Theorem 7

**(explicit bound)**. Let φ have four continuous derivatives on [0, 1], write ∥·∥ for the maximum on [0, 1] and g(t) = (½ − t)φ″(t). For every n ≥ 2 and x ∈ [0, 1],

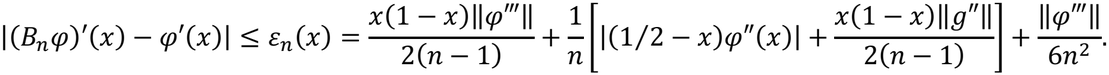

*Proof*. By Lemma 1, (B_n_φ)′(x) = ∑_i_ p_i,n−1_(x) n[φ((i + 1)/n) − φ(i/n)]. Expanding about the midpoint m_i_ = (i + ½)/n, n[φ((i + 1)/n) − φ(i/n)] = φ′(m_i_) + r_i_ with |r_i_| ≤ ∥φ‴∥/(24n^2^). With t_i_ = i/(n − 1), m_i_ = t_i_ + (½ − t_i_)/n, so φ′(m_i_) = φ′(t_i_) + g(t_i_)/n + r′_i_ with |r′_i_| ≤ ∥φ‴∥/(8n^2^). Summing against p_i,n−1_(x), (B_n_φ)′ = B_n−1_[φ′] + B_n−1_[g]/n + R with |R| ≤ ∥φ‴∥/(6n^2^). Finally, for any f with two continuous derivatives, |B_m_ f(x) − f(x)| ≤ x(1 − x)∥f″∥/(2m), because B_m_ reproduces linear functions and B_m_(t − x)^2^ = x(1 − x)/m; apply this with f = φ′ and f = g, m = n − 1. ∎

The leading terms of ε_n_ are of the same order, 1/n, as the expansion E/n of Theorem 3, with maxima in place of values and the two parts of E bounded separately, so the bound is of the right order. The four continuous derivatives are needed only for ∥g″∥, since g″ = −2φ‴ + (½ − t)φ⁗. Because the rest points solve (B_n_φ)′(x) = γ with γ = nc (Lemma 3), Theorem 7 gives guaranteed positions.

### Corollary 7

**(certified position of the equilibria)**. Let x_0_ ∈ (0, 1) solve φ′(x_0_) = γ, and let I = [x_0_ − r, x_0_ + r] ⊂ (0, 1) be an interval on which |φ″| ≥ κ > 0. If ε = max_I_ ε_n_ < κr, then I contains an interior rest point at which β changes sign in the same direction as φ′ − γ, so that it is stable if φ″(x_0_) < 0 and unstable if φ″(x_0_) > 0, and every rest point in I lies within ε/κ of x_0_. If b is S-shaped as in Theorem 2, there is no other rest point of that stability type in (0, 1), so in the stable case the certified rest point is the stable mixture.

*Proof*. Let G = φ′ − γ and G_n_ = (B_n_φ)′ − γ = nβ. On I, |G(x)| ≥ κ|x − x_0_| by the mean value theorem, so at the ends of I, |G| ≥ κr > ε ≥ |G_n_ − G|, and G_n_ has the same signs there as G. So G_n_ changes sign across I in the same direction as G. In one dimension a rest point at which β changes from + to − is attracting and one at which it changes from − to + is repelling, whatever its multiplicity, which gives the stability type. At any rest point x in I, κ|x − x_0_| ≤ |G(x)| = |G(x) − G_n_(x)| ≤ ε. Finally, for an S-shaped benefit B rises and then falls (P4), so B = c has at most one root at which B falls and at most one at which it rises. ∎

For the logistic benefit the norms are bounded by explicit multiples of powers of s (for example 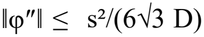 and ∥φ‴∥ ≤ s^3^/(8D), the latter with equality when 0 < h < 1). In practice one chooses r to make ε/κ as small as possible, since κ depends on r. For h = 0.4, s = 10 and c = 1.2/n, with ∥φ‴∥ = 127.6 and ∥g″∥ = 285.5, Corollary 7 certifies the stable mixture from n = 38 on: within 0.088 of x_0_^+^ at n = 40, 0.0061 at n = 320 and 0.0015 at n = 1,280, while the true distances are 0.011, 0.0017 and 0.00045 (Figure 6b). The certified radius is three to eight times the true distance. Theorem 7 itself is nearly sharp: for other smooth benefits the true error reached 0.98 of the bound, and the bound held in 300 of 300 random tests on the logistic benefit.

Theorem 7 and Corollary 7, except its final sentence on S-shaped benefits, have also been verified formally: their proofs were written in the proof assistant Lean 4 with the Mathlib library, and every step was checked by computer against statements that match those given here (Sections 14 and 15).

In short, the large-group formulas come with an explicit error bound valid for every group size, so that the position of each equilibrium can be guaranteed rather than only approximated.

## 12 Numerical verification

Every result was checked against a computation that does not use the result itself; all checks passed. Rest points were found by certified root isolation (de Casteljau subdivision; Lane & Riesenfeld 1981), so a missed or spurious root would show as a disagreement (Table 2). The algebra of the logistic formulas (the derivatives of φ, Corollaries 4 and 5, the formula of Theorem 6 and the constants of Theorem 7) was also checked symbolically. In short, every theorem, proposition and corollary agrees with an independent computation, and the asymptotic statements show the predicted orders of convergence.

## 13 Discussion

The three questions of the Introduction now have exact answers. Producers can persist only when the cost is below the maximum of the gradient of selection; for S-shaped benefits the outcome is one of five types fixed by the cost, the first and last increments of the benefit and that maximum (Theorem 2), and it changes only at a fold or at two transcritical points (Theorem 5). In large groups this gives a critical group size above which producers are lost, of order 1/c for a smooth benefit and 1/c^2^ for a step-like one (Corollaries 5 and 6). The stable mixture lies where the classical closed forms place it, to first order, with a known correction and a guaranteed error (Theorems 3 and 7); it falls as the cost or, in large groups, the group size increases, and it rises with the threshold except close to collapse (Propositions 5–7). And because selection follows the potential V rather than mean fitness, when the benefit never decreases every stable mixture lies below the frequency of producers that maximises mean fitness (Corollaries 1 and 3), with a loss that, for a steep benefit, approaches half of the attainable benefit just before collapse (Theorem 6).

### Relation to previous work

Propositions 1 and 2 are Peña et al.’s Results 1 and 5; for sigmoid benefits they were first stated, with strict inequalities, by Archetti (2013). Theorem 2 is the classification of Archetti (2013, 2018) made exact: Proposition 3 explains why the cases “both pure populations stable” and “stable mixture only” are separated by h = ½, and gives the exact condition 1 < nh < n − 1 for bistability. That every two-strategy population game has a potential is known (Sandholm 2001); what Theorem 1 and Corollary 2 add is the explicit potential, its link to mean fitness, and the consequence that mean fitness rises at every mixed equilibrium. The link itself, 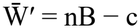, is the public goods case of an identity of Matessi & Karlin (1984, 1986) (Remark after Corollary 2), and the conditions of Proposition 1 for invasion when rare and when common were first given, for altruism in randomly formed groups, by Matessi & Jayakar (1976) and, independently, Cohen & Eshel (1976), who also found the bistable case of the threshold game. Theorems 3 and 4 put Archetti’s approximations on a proved footing, with orders of error, and replace the step-function formulas with a proved asymptotic law. Lemmas 4–6 identify the peak in that law with the envelope of the Bernstein basis (Mabry 2003; Mabry & Ábrego 2004), as first noted by Archetti (2018). This recovers the closed form of De Jaegher (2020), and it links threshold games to the square-root law of voting power (Penrose 1946). Sections 8–11 have no counterpart in either paper: the bifurcation structure, the comparative statics (which correct the claim of Archetti (2013) that the stable frequency always rises with the threshold), the closed-form fitness loss and the explicit error bounds.

### Biological reading

Corollary 1 is a quantitative tragedy of the commons: at a stable mixture of producers and non-producers the population would grow faster with more producers, and the shortfall is set by the cost, the slope of mean fitness there being (n − 1)c. Corollaries 5 and 6 say how large a group of interacting cells can be before production collapses. For a smooth dose–response this size scales as s/(4cD), inversely with the cost; for a switch-like response it scales as 1/c^2^. Lemma 3 has a practical consequence for experiments: the mean fitness of mixed populations is the Bernstein polynomial of the benefit minus a straight line in x, and adding a linear term az to the benefit profile and a to the cost leaves it unchanged, so mean fitness alone cannot separate the cost from the linear part of the benefit. Estimating c needs the fitness of producers and non-producers measured separately, or the change in their frequencies. Theorem 6 puts a number on the tragedy: in large groups the stable mixture forfeits a fraction 1 − φ(x_0_^+^) of the attainable benefit, close to half for a steep benefit just before collapse, after which the loss is total. Proposition 7 qualifies the argument of Archetti (2013) that treatments which sequester a growth factor, and so raise the threshold, increase the frequency of producers: this holds except close to collapse.

### Limitations

Theorem 1 needs a constant cost; with a cost that depends on the number of producers a potential still exists, but it is no longer a shifted mean fitness. All results assume an infinite, well-mixed population with random group formation and replicator dynamics. Theorem 3 covers simple rest points away from the ends of [0, 1]; near a fold, where two rest points merge, the expansion breaks down and a separate local analysis is needed. Theorem 4 fixes the ratio of the cost to the peak of the binomial probability; other scalings give other limits. Monotonicity in group size for every n (Conjecture 1) remains open, and the enclosures of Corollary 7, although rigorous, are three to eight times wider than the true error.

### Next steps

In short, the method of Archetti (2013, 2018) is now a set of theorems: what selection does follows from the gains, how well the population does follows from Theorem 1, and where the equilibria lie in large groups follows from Theorems 3 and 4. The natural next steps are the open points above: a proof that the stable mixture falls with group size for every n (Conjecture 1); a local analysis near the fold, where the two interior rest points meet; limits for other scalings of the cost in Theorem 4; and sharper constants in the explicit bounds of Theorem 7 and Corollary 7. Two observations about nonlinear public goods (Archetti, Scheuring & Yu, in preparation) are special cases of the results here. The ‘origin problem’, how rare producers can increase, is the existence of an unstable tipping point (cases 2 and 3 of Theorem 2); it is absent only when the first gain is positive (cases 4 and 5), and for the logistic benefit case 4 requires h < ½ (Proposition 3). The observation that mixed groups grow fastest at intermediate frequencies of producers is Corollary 3, which places that peak above the stable mixture (Corollary 1). The effects of population structure, density and variable group size need other models and are not treated here.

## 14 Numerical computations

All computations used Python 3 with NumPy, SciPy and mpmath. Bernstein polynomials were evaluated by matrix products of binomial probabilities, and rest points were found by certified root isolation on the Bernstein coefficients (de Casteljau subdivision, with a sign-change count of 0 or 1 on each piece certifying the piece, then Brent’s method on the polynomial of that piece). Stability was read from the sign of β just above each root. The tests of Proposition 3 used 60-digit arithmetic, because for very negative thresholds and steep benefits the increments fall below double-precision resolution. Random parameters were drawn uniformly over the ranges given in the table of Section 12, with fixed seeds. The largest group sizes in Corollaries 5 and 6 were found by bisection on n (smooth benefit) and by direct search (threshold benefit). For Lemmas 4–6, M_n,k_ was computed from its closed form in logarithms; the peak 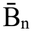 in Approximation 1 was found on a grid of 4,001 values of x refined around the maximum, and its largest group by bisection on n, as for Corollary 5. Derivatives with respect to h in Section 9 were taken by finite differences of exact rest points (step 10^−4^ at finite n, 10^−3^ at n = 800), and the explicit bound of Theorem 7 used maxima of the derivatives over 20,000 points.

## 15 Formal verification in Lean

Theorem 7 and Corollary 7 were also verified formally in Lean 4 (de Moura & Ullrich 2021) with the Mathlib library (The mathlib Community 2020), using Lean v4.37.0-rc1 on 25 Nov 2026 at live.lean-lang.org. The statements were written in a separate file (PublicGoods_Thm7_challenge.lean, Supplementary Material) of definitions and theorem statements without proofs, read against the paper, and the proof file (PublicGoods_Thm7_verified.lean, Supplementary Material) was then checked against it with the Comparator tool, which confirms that the proofs establish exactly those statements and use only Lean’s standard axioms. The formal statements take φ, φ′, …, φ⁗ as functions with the stated derivatives on [0, 1] and any upper bounds M3 ≥ ∥φ‴∥ and G2 ≥ ∥g″∥, which slightly generalises the paper. Two pieces were not formalised: Lemma 1, the classical formula identifying n∑p_i,n−1_(x)[φ((i + 1)/n) − φ(i/n)] with (B_n_φ)′, which the formal proofs do not use; and the last sentence of Corollary 7, which rests on P4. The identity nβ = (B_n_φ)′ − nc that links the bound to the rest points was verified. We formalised only Theorem 7 and Corollary 7 because they are the results most exposed to errors that numerical checks cannot catch: their proofs are long chains of inequalities with explicit constants, and they claim bounds for every group size, which no finite computation can confirm. The other results are either exact identities, checked numerically (Section 12), or consequences of the classical properties P1–P5 of Bernstein polynomials, which are not yet in Mathlib. Lemmas 4–6 were not formalised for the same reason: Lemma 4 is an identity, Lemma 5 is a direct substitution of Robbins’ (1955) classical bounds, and Lemma 6 has a two-line elementary proof; all three were checked exhaustively over the ranges of Table 2. Approximation 1 is a heuristic and is not claimed as a theorem. Formalising those would mean building that part of the theory first, a large effort that would add little to the confidence given by the symbolic and certified numerical checks. The large language model Claude (Anthropic) was used to develop, write and check proofs; to write the Lean formalisation of Theorem 7 and Corollary 7; and to carry out an independent line-by-line check of all proofs and a symbolic check of the algebra of the logistic formulas. All results were verified as described in this section and in Section 12, and the author reviewed the final text.

## Statements and Declarations

### Funding

No funding was received for this work.

### Competing interests

The author has no relevant financial or non-financial interests to disclose.

### Data and code availability

No new data were generated. Python code for every numerical check and figure, Mathematica notebooks for the figures, and the Lean files of the formal verification are available at and are described in the Supplementary Material.

## Appendix

### Glossary

Bernstein polynomial: A polynomial written as a weighted sum of the binomial probabilities p_i,m_(x); the weights are its coefficients.
Envelope of the Bernstein basis: Ψ_m_(x), the largest of the binomial probabilities p_i,m_(x) at x; 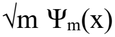 tends to 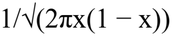 (Mabry 2003; Mabry & Ábrego 2004).
Formal verification: A proof written in a proof assistant, here Lean 4 with its mathematics library Mathlib, in which a computer checks every logical step from the definitions and a small set of standard axioms.
Gains: d_i_ = b(i + 1) − b(i) − c, what an individual gains by producing when i of the other group members produce.
Gradient of selection: β(x), the fitness of producers minus that of non-producers at producer frequency x.
Increments: Δb_i_ = b(i + 1) − b(i), the extra benefit one more producer brings.
Local de Moivre–Laplace theorem: The approximation of a binomial probability by a normal density, with an error that vanishes uniformly near the mean.
Lyapunov function: A quantity that never decreases along the dynamics; its local maxima are the stable rest points.
Mean fitness: 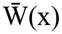, the average fitness of the population.
Pivotal: A producer is pivotal when its contribution decides whether the threshold is reached, that is, when exactly k − 1 of the other n − 1 group members produce.
Potential: Here 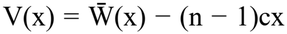, a function whose derivative is proportional to the gradient of selection.
Replicator dynamics: 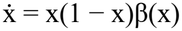: the producer frequency rises where producers are fitter.
Rest point: A frequency at which the dynamics stop; stable if nearby populations return to it.
Sign change: A switch from positive to negative or back in a sequence, ignoring zeros.
Voronovskaya’s theorem: The statement that a Bernstein polynomial approximates a smooth function with an error of order 1/m whose leading term is known exactly; Floater’s theorem extends it to derivatives.

## Notes

### Competing Interest Statement

The authors have declared no competing interest.

### Summary of Updates

This version corrects two statements about mean fitness, makes smaller corrections, and adds panels to every figure. The other results and their proofs are unchanged. Correction: the statement that mean fitness is highest above every stable mixture now requires that the benefit never decreases. A counterexample is added, and the Abstract, Introduction and Discussion are corrected accordingly. The fitness lost just before collapse is about half of the attainable benefit only for a steep benefit. The theorem, Abstract and Discussion are qualified accordingly. Smaller corrections in several statements and in the sections on numerical checks and formal verification. Every figure has new panels that repeat the original ones over ranges of the parameters. Table 2 has extended checks.

